# SIMUV: A Mass Spectrometry Workflow to Detect *de novo* Protein Proximity Networks in Heart Tissue

**DOI:** 10.64898/2026.12.18.775033

**Authors:** Hugo Amedei, Olexandr Dybkov, Dana El Chami, Sareen Muthyala, Olivia Langer, Lisa Neuenroth, Sunayana Syed, Brian Foo, Kyriakos N. Papanicolaou, Brian O’Rourke, Stephan E. Lehnart, Henning Urlaub, D. Brian Foster, Christof Lenz

## Abstract

Protein-protein interactions are the engines of molecular functions in cardiac tissue, such as contraction/relaxation, calcium homeostasis, and bioenergetics. State-of-the-art methods to identify these interactions include complexome profiling (CP) and large-scale crosslinking mass spectrometry (XL-MS). However, the false-positive rates associated with individual methods increase the risk of unsuccessful downstream biochemical validation, thereby limiting scientific progress. Systematically cross-validating CP and XL-MS is a promising strategy to detect protein networks *de novo*. Here, we introduce SIMUV (Serial Integration and Mutual Validation), a systematic approach to generate robust protein networks by combining these orthogonal methods through serial false discovery-controlled integration. Using adult mouse cardiac tissue as a test case, we first developed an ex vivo XL-MS protocol employing two homobifunctional crosslinkers, disuccinimidyl sulfoxide (DSSO) and bis(sulfosuccinimidyl) suberate (BS3), with crosslinked peptides identified by data-dependent acquisition mass spectrometry. In parallel, we performed CP using near native separation of protein complexes by size-exclusion chromatography and detection by data-independent acquisition mass spectrometry. By applying our SIMUV approach, we generated a proximity network comprising 185 nodes and 140 edges, highlighting a novel putative interaction between sarcoplasmic/endoplasmic reticulum Ca²⁺-ATPase 2a (SERCA2a) and von Willebrand factor A domain-containing protein 8 (VWA8) at the interface of mitochondria and the sarcoplasmic reticulum (SR). This association was supported by convergent evidence from XL-MS, CP, co-immunoprecipitation (Co-IP), and confocal microscopy, with consistent coelution profiles observed in left and right ventricular cardiomyocytes. Together, our findings establish SIMUV as a versatile framework for detection of high-confidence interactomics de novo, and provide novel insight into the structural organization of mitochondria-SR contact sites.

**Graphical Abstract:** 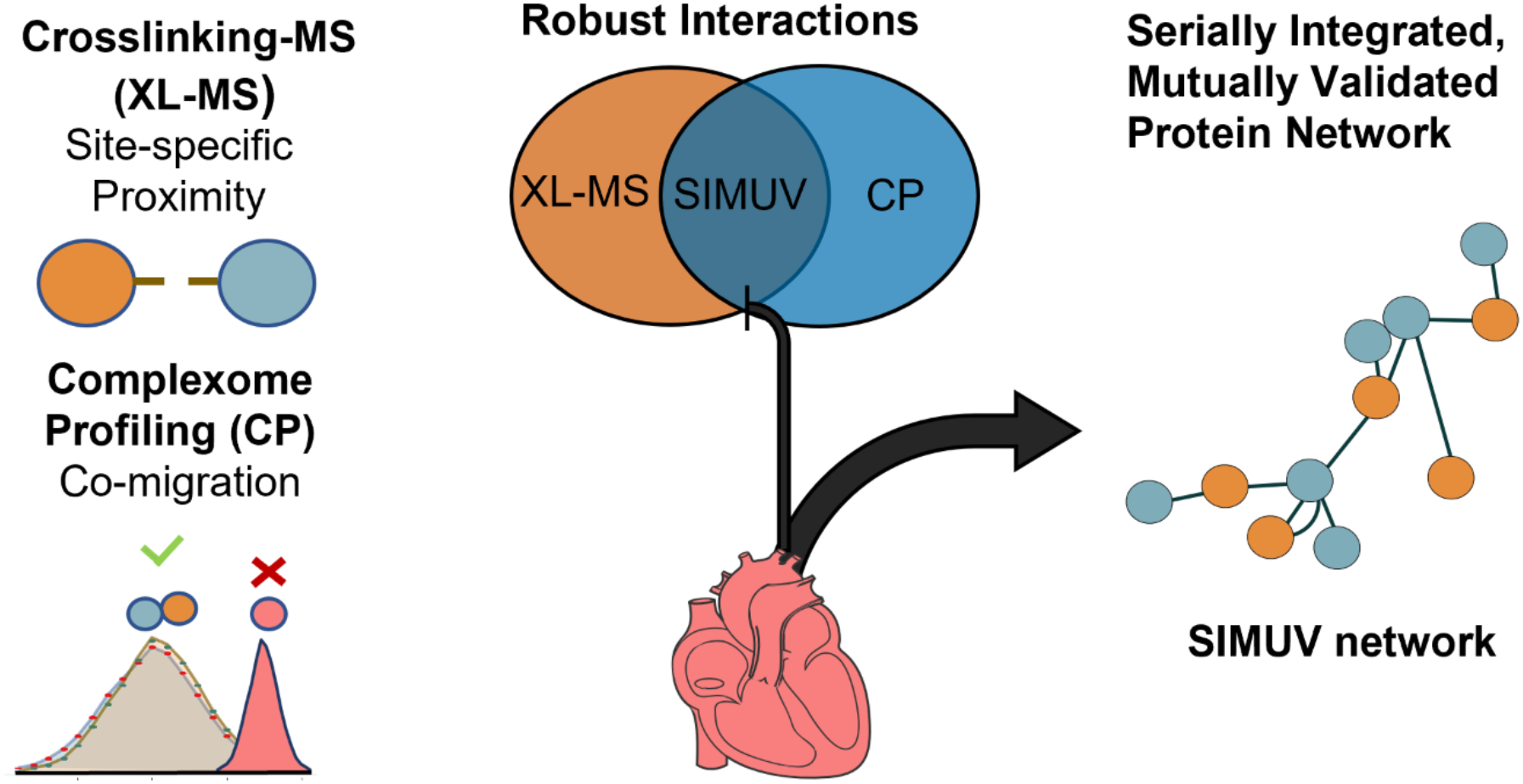

## Introduction

Cardiovascular diseases (CVDs) remain the leading cause of mortality worldwide. Systems biology approaches that integrate multi-omics with mechanistic modelling are yielding new insights into the pathogenesis of heart failure^1,2^ and CVD^3–6^. Mass spectrometry-based proteomics is a key pillar of this approach, revealing proteins whose abundances change most dynamically in the diseased state. Indeed, changes in protein abundances will often provide clues about the potential activity of a metabolic or signalling pathway. There is, however, a growing appreciation that the proteome in health and disease is greater than the sum of the individual protein abundances, as illustrated by recent studies pointing to the roles of posttranslational modifications (PTMs) or the organization of large biomolecular complexes in cardiac and vascular pathogenesis^7–9^. Our current knowledge of cardiac protein interactions remains limited, as illustrated by underrepresentation of cardiac protein complexes in curated databases, with only approximately 1% of the 8,132 annotated complexes in CORUM 5.3^10^ derived from cardiac experimental sources (April 2026 release). Consequently, understanding cardiovascular pathogenesis requires robust methods that capture not only which proteins and PTMs are present, but also how they associate and reorganize within the cellular environment.

Protein interactomics is the systematic study of protein-protein interactions (PPIs) that define protein complexes, which in turn constitute the basis of cellular architecture, metabolons and signalling nanodomains. These interactions range from strong and long-lived to weak and transient associations. Recent advances in protein proximity labelling technologies, such as TurboID^11^ and Apex^12^, allow for detailed assessments of a target protein’s immediate vicinity within the cell, including transient interactions in the target’s proximity up to 100 Å (10 nm)^13^. Proximity labelling, however, requires definition of a target protein and is therefore hypothesis-based by nature. In contrast, crosslinking mass spectrometry (XL-MS)^14–19^ allows for the largely unbiased detection of proximal proteins in the 5-30 Å range depending on the crosslinking chemistry used, highlighting both inter- and intra-protein interactions. Increasingly, XL-MS is complemented by complexome profiling (CP)^20–22^, although a unified bioinformatic framework to integrate both approaches is lacking.

XL-MS describes an approach where a multifunctional crosslinking reagent is added to protein complexes, cellular compartments or even whole cells and tissues, and covalently links spatially adjacent moieties of proteins.^23^ The chemical selectivity and distance constraints introduced by the crosslinker provide highly specific information on protein proximity and *bona fide* protein interaction interfaces. Crosslinked dipeptides are subsequently identified by bottom-up proteomics. Searching crosslinked peptides against sequence databases has been computationally taxing, making system-wide XL-MS a challenge for non-cleavable crosslinkers, such as for example BS3^24^. However, the advent of MS-cleavable crosslinkers that yield diagnostic ions^23^ has greatly simplified database search-space, making system-wide XL-MS studies more tractable, including applications in cardiovascular research^14,17–19^.

Complexome profiling combines the fractionation of protein complexes under near-native conditions by either size exclusion chromatography (SEC)^6,25–27^ or blue native gel electrophoresis (BNE)^9,28–30^; their detection in these fractions by unbiased, quantitative bottom-up mass spectrometry; and finally, the inference of candidate protein complexes from coelution/comigration patterns^30–33^. Focused on cardiovascular interactomics, we first established a BNE-based workflow^9^ and a rapid differential analysis of CP experiments^30^. More recently, we extended cardiac CP to a workflow for the profiling of high molecular weight protein complexes in cardiac tissue that combines the use of novel SEC stationary phases, data-independent acquisition mass spectrometry (DIA-MS) detection and quantification and a sensitive differential analysis approach focused on apparent molecular weight shifts rather than detection of chromatographic peak shapes. It allowed us to identify mitochondrial impairment and potential changes at the intercalated disc in presymptomatic mice carrying a heterozygous PLN-R14del mutation^6^.

Complexome profiling and XL-MS are powerful methods for protein-protein interaction detection that have benefitted from the development of custom computational tools^6,30,34–39^ for robust identification of PPIs. Nevertheless, each method has the potential to be confounded by false discovery, in particular when applied system-wide. Importantly, the distinct sources of false positives associated with these orthogonal methods provide a rationale for their mutual validation. This prompted us to develop an R package, mCP, to evaluate the false discovery rate (FDR) in CP studies^30^, while many other approaches have been developed to control the FDR in XL-MS studies^40–42^. However, if performed in tandem, the opportunity for mutual cross-validation between XL-MS and CP datasets promises to drastically increase the statistical power to identify and quantify PPIs.

In this study, we introduce SIMUV, a systematic workflow integrating XL-MS and CP under stringent FDR control to identify protein interaction networks de novo in cardiac tissue. Specifically, candidate protein-protein interactions identified by XL-MS are subsequently evaluated against CP datasets under a unified false discovery control framework, generating protein networks supported by both orthogonal methods. Among our findings, we highlight a previously unreported putative interaction between SERCA2a and VWA8 at the sarcoplasmic reticulum–mitochondrial interface. This interaction was further investigated through structural modelling with AlphaFold, co-immunoprecipitation in cardiac tissue, cross-referencing with cardiomyocyte-derived complexome profiles, and immunofluorescence-based colocalization in cardiomyocytes. Together, these complementary lines of evidence support a potential molecular link between cardiac calcium handling and mitochondrial function.

## Experimental Procedures

### Animal Studies

Mouse heart isolation was performed in accordance with directive 2010/63/EU of the European Parliament and in keeping with NIH guidelines. The use of wild type (WT) C57BL/6J mice as a source of cardiac tissues for assay development is covered by the institute’s animal protocols 11/2 and 22/19, reviewed and approved by the institutional animal committee of the University Medical Center Göttingen, and by the veterinarian state authority (LAVES, Oldenburg, Germany). Procedures involving the use of primary neonatal rat ventricular myocyte isolations were performed at Johns Hopkins School of Medicine and approved by the Institutional Animal Care and Use Committees (IACUC) at the Johns Hopkins School of Medicine.

### Ventricular tissue and isolation of enriched membrane fractions

Mouse tissues were isolated as previously described^6^. Briefly, mice were anesthetized using isoflurane and euthanized by cervical dislocation. The hearts were perfused using a Langendorff setup at a flow rate of 4 ml/min^43^, snap-frozen and stored at -80°C until use.

### Primary neonatal rat ventricular myocytes (NRVMs) isolation

NRVMs were isolated from P0-P1 rats of either sex using enzymatic dissociation, according to a standard methodology as previously described^44–46^. After a preplating step to remove fibroblasts and nonmyocytes cells, enriched cardiomyocyte suspensions of 0.5 × 10^6^ cells/ml, in Dulbecco’s modified Eagle’s medium supplemented with 10% FBS, were seeded at a density of 1.00× 10^5^ cells per chamber in ibidi μ-Slide (Cat. No. 80426), previously coated with 0.1% bovine gelatine (Cat. No. G9391, Sigma). Finally, cells were incubated at 37 °C, 5% CO2 for 24 hr, for confocal experiments.

### Crosslinking in whole ventricle tissue BS3 and DSSO

Ventricular tissues from two wild-type 28-week-old female mice (n = 2) were weighed and placed on a glass plate at 4°C. The tissues were then minced with a scalpel, transferred to a 2 ml glass grinder tube, and resuspended in ice-cold crosslinking lysis buffer (XL-lyB) modified from a previous crosslinking cardiac study^14^ (300 mM sucrose, 0.2 mM EDTA, and 10 mM HEPES, pH 7.4). Complete protease-inhibitor (Roche, cat. 11836170001) and PhosStop (Roche, cat. 4906845001) were resuspended in 10 µl of XL-LyB buffer per mg of tissue and disrupted using potter homogenizer (RW20 digital, IKA) with two cycles of 25 strokes at 2000 rpm. The supernatants were further disrupted by passing through a 27 G syringe 10 times and centrifuged at 1000 x g for 10 min at 4°C. The concentration of the supernatants was measured by Protein Assay BCA Kit (Pierce). Lysates were further diluted to a protein concentration of 3.68 mg/ml. The crosslinking reaction was performed on 200 µl lysates (3.68 mg/ml protein concentration) using 3.68 mM (1x) or 7.36 mM (2x) BS3 (Pierce ref. A39266) or DSSO (Thermo Scientific ref. A33545). Both BS3 and DSSO were dissolved in anhydrous DMSO (Invitrogen) at 50 mM immediately prior to the reaction. Complete mini tablet (Roche) and a PhosStop tablet (Roche) were omitted at this stage to avoid potential interference with crosslinking reactions. The crosslinking reaction was performed at 4°C for 120 minutes, during which samples were rotated at 600 rpm. The cross-linking reaction was quenched with 20 µl of Tris 50 mM (pH 7) for 30 min at 4°C. Samples were stored at -20°C until digestion for bottom-up proteomics.

### Preparation of Crosslinked Samples for fractionation and LC-MS/MS

Crosslinked lysates (200 µg per sample; two biological replicates for each of the two crosslinkers) were precipitated using an acetone–ethanol procedure. Samples were mixed with five volumes of ice-cold acetone, vortexed thoroughly, and incubated at −20°C overnight. Precipitated proteins were collected by centrifugation for 30 min at 4°C, the supernatant was removed, and the protein pellet was washed with 80% ethanol using a volume equivalent to the initial sample volume. Following a second centrifugation for 30 min at 4°C, the ethanol was removed and the pellets were briefly air-dried. Protein pellets were subsequently processed using the urea-based protocol for crosslinked samples described by Chavez et al^15^. Briefly, pellets were resuspended in freshly prepared 8 M urea buffer, reduced with TCEP to a final concentration of 5 mM, and alkylated with iodoacetamide (IAA) to a final concentration of 10 mM. Samples were then diluted 10-fold with 100 mM NH₄HCO₃ and digested overnight at 37°C with trypsin (Promega) at a protein-to-enzyme ratio of 20:1. Peptides were desalted using Pierce columns, eluted with 60% acetonitrile (ACN) containing 0.1% trifluoroacetic acid (TFA), and dried by vacuum centrifugation.

### Offline Basic Reverse-Phase Fractionation (bRP-HPLC)

Crosslinked peptide digests (200 µg) were fractionated by basic reverse-phase HPLC using an xBridge C18 column (3.5 µm, 1 × 150 mm; Waters). Peptides were dissolved in 2% acetonitrile (ACN) containing 20 mM ammonium hydroxide and separated using a 4–36% ACN gradient in 20 mM ammonium hydroxide over 45 min at a flow rate of 60 µl min⁻¹, following the standardized fractionation procedure as previously described^47^. Fractions were collected at 1-min intervals, concatenated into 12 final fractions, vacuum dried, and stored at −20°C until LC-MS/MS analysis.

### LC-MS/MS of Fractionated Crosslinked Peptides

Fractionated crosslinked peptide samples were analyzed in technical duplicate using an Orbitrap Exploris 480 mass spectrometer coupled to a Dionex UltiMate 3000 RSLCnano system (Thermo Fisher Scientific). Peptides were separated on a 35 cm × 75 µm C18 column packed with 3 µm ReproSil-Pur 120 C18-AQ particles (Dr. Maisch) maintained at 50 °C. Chromatography was performed at 300 nL/min using a 120 min method, starting at 5% solvent B, increasing to 11% B at 3 min and linearly to 46% B at 108 min, followed by a wash at 90% B and re-equilibration at 5% B. Full MS spectra were acquired from m/z 350–1550 at 120,000 resolution with a normalized AGC target of 300% and a maximum injection time of 60 ms. Data-dependent MS/MS acquisition was performed using a 3 s cycle time, selecting precursor ions with charge states 3–8 and intensities ≥10,000. Precursors were isolated using a 1.6 m/z window and fragmented by HCD at 28% normalized collision energy. MS/MS spectra were acquired at 30,000 resolution with an AGC target of 80%, a maximum injection time of 120 ms, and a first mass of m/z 110. Dynamic exclusion was set to 30 s with a ±10 ppm mass tolerance.

### PPIs Crosslinking Search Parameters for BS3 and DSSO

The pLink2.3.11 search engine (available at pfind.org/software/pLink) was used to identify protein-protein cross-links in samples treated with BS3. The search was conducted against the top 402 proteins detected in the lysates. The top 400 proteins plus two selected proteins of interest phospholamban, enolase 2, from samples shown in Supplementary Fig. S2 selected based on the highest sum of IBAQ values obtained from the MaxQuant DDA search (vers. 2.4.10.0) output of non-crosslinked lysates (n = 2, two technical replicates). The MS1 error tolerance was set to 6 ppm, with an MS2 error tolerance of 20 ppm and an FDR threshold of 5% at the PSM level, applied separately to intra- and interprotein crosslinks, other parameters were according to the guidelines of the developer^48,49^. MeroX^50^ (vers. 2.0) was employed to identify protein-protein cross-links in samples treated with DSSO. The search was performed in proteome-wide search mode, with MS1 and MS2 mass tolerances of 6 and 20 ppm, respectively, a minimum MeroX score of 50, and an FDR threshold of 1%. All identified proteins detected in the non-crosslinked lysates were included in the FASTA file search.

### SEC-CP of enriched membrane fractions (EMF) from mouse cardiac tissue

SEC-CP was performed on enriched membrane fractions from left ventricular tissue using an identical protocol in two independent datasets: one generated in this study (n = 1) and the second replicate for the analysis was taken from Foo et al., 2024^6^. Briefly, heart tissues were homogenized in ice-cold sucrose homogenization buffer containing 250 mM sucrose, 20 mM imidazole, 6 mM EDTA, 6 mM Tris-HCl, pH 6.8, supplemented with EDTA-free protease inhibitor cocktail, and EMFs were obtained by differential centrifugation at 100,000 × g. Membrane pellets were resuspended and solubilized with Octaethylene glycol monododecyl ether detergent (C12E8) at 4°C. The supernatant was clarified by centrifugation 30000 x g for 30 min, and solubilized protein complexes separated under native conditions using size exclusion chromatography (Agilent Bio-SEC-5 column) on an ÄKTA Pure 25 system. Ninety-six fractions were collected, denatured, reduced, alkylated, and digested with trypsin prior to desalting.

### LC-MS/MS of SEC-CP Samples

Peptides were analyzed in technical duplicates by LC–MS using a 12.5 min DIA-PASEF gradient on a timsTOF Pro 2 mass spectrometer as previously described^6,30^. DIA complexome profiling datasets (SEC-CP) were analyzed using DIA-NN (version 1.8.1)^51^. The searches were done using a dedicated empirical DIA/MS LV tissue library. Briefly, the spectral library used for SEC-CP analysis was generated in DIA-NN from fractionated DIA-PASEF files from Foo et al.,2024^6^, comprising 12 peptide fractions of two different detergent soluble fractions of membrane isolated from LV tissue, each acquired in two technical replicates^6^. The resulting library was subsequently used for DIA-NN analysis of the SEC-CP fractions and is available through ProteomeXchange under accession PXD081463. The DIA-NN search was performed with MS1 maximum bias of 80 ppm, robust liquid chromatography (LC) in high precision mode, enabled library-free search, library generation with smart profiling, deep learning-based spectra, neural network classified single-pass mode, cross normalization with retention time dependency using match between runs, utilization of isotopologues, exclusion of shared spectra, and active heuristic protein and gene protein inference. Retention times (RTs) and ion mobilities (IMs) predictions were activated. During the process of creating a spectrum library, the in silico projected spectra were kept if they were considered to be more reliable than the experimental ones. Quantification was performed using the fixed-width center of each elution peak. The UniProtKB mouse reference proteome downloaded on April 14^th^, 2022 was employed. Additionally, 51 reference contaminants were included.

### Complexome Profiling Data Refinement and Comparison EMF Tissue

The complexome profiling dataset was refined as previously described^6^. Briefly, the refinement eliminates proteins from the matrix with a Pearson’s coefficient of correlation of <0.5, as well as proteins detected in only one of the two technical replicates. We performed an alignment of the EMF in tissue CP dataset from Foo et. al., 2024 and this publication by using the described complexome profiling alignment tool, COPAL^34^ with an alignment of 81 fractions per dataset.

### Experimental Design and Statistical Rationale

The SIMUV analysis was performed using the mCP software^30^. Briefly, mCP requires two datasets as input for the detection of candidate PPIs: an experimental CP matrix and target list of candidates to detect protein complexes in the original paper^30^, CORUM database^52^. For the SIMUV approach, we employed the experimental PPIs detected by XL-MS as a target list. The employed target list consisted of the union of all binary interactions detected across the XL-MS experimental conditions, comprising to biological replicates (n = 2), each independently crosslinked with DSSO and BS3. The CP matrices employed were two independent complexome profiling datasets, Foo et al., 2024 and the dataset generated in the present study (n = 2). The integration of these orthogonal experimental approaches was designed to increase confidence in the detection of PPIs.

The detection of interactions was performed using the mCP R package with default settings including dynamic mode, a filter value of 0.81, 185 Monte Carlo simulations, Pearson correlation methods (default). Molecular weight calibration values are specified in Supplementary Table S1. Briefly, the mCP R package evaluates every candidate binary interaction against the CP matrix using Monte Carlo simulations to estimate the FDR. An FDR threshold of 5% was applied. During manual curation, protein pairs involving different UniProt accessions corresponding to the same gene were excluded.

For the randomization analysis, ten degree-preserving randomized PPI networks, each comprising 747 candidate protein pairs, were generated from the original XL-MS-derived network. Each randomized network was independently evaluated against both experimental SEC-CP datasets using identical mCP parameters. The union of retained PPIs was generated for each randomization, and protein pairs present in the original XL-MS-derived network were subsequently excluded. PPI retention and STRING representation were calculated independently for each randomization and summarized as mean ± standard deviation.

### Co-immunoprecipitation of EMF of endogenous phospholamban

The Co-IP was performed using four biological replicates (n = 4) from 28-week-old male mice. Enriched membrane fractions were prepared using the SEC-CP protocol, and the EMFs were solubilized in C12E8 as previously described. A total of 200 µg EMFs were incubated with 12.5 µg of PLN antibody (Thermo Fisher Scientific, MA3-922) or 12.5 µg of control mouse IgG (Santa Cruz Biotechnology, sc-2025) per biological replicate for 10 min at 4°C with rotation. Next, 50 µL of magnetic beads (Dynabeads Protein G, Thermo Fisher) previously washed twice with CHAPS buffer (10 mM NaCl, 50 mM Tris-HCl pH 7.4, 1% CHAPS, 1 mM EDTA, supplemented with a protease/phosphatase inhibitor cocktail), were added to the mixture antibody-lysate. The mixture was further incubated in a total volume of 1 ml (in proportion 9 CHAPS buffer: 1 lysate) for 3 h at 4°C with rotation. After incubation, samples were placed on a magnetic rack and the supernatant was collected as the “flow-through.” The beads were washed three times with 600 µl of the CHAPS-buffer for 10 min per wash at 4°C with rotation. For elution, the beads were incubated in 40 µl of 2× SB buffer at 70°C for 10 min in an Eppendorf Thermomixer (Thermo Fisher Scientific) with vigorous mixing, and the final supernatant was collected. Half of the eluate was analyzed by in-gel digestion DIA-MS and the other half by western blotting (**Supplementary Fig. S6 and S7,** respectively).

### Western blot analysis of Co-IP Samples

Co-IP samples from EMF were resolved by SDS–PAGE on 4–20% Tris/HCl gels (20 µL per lane; 60 V for 30 min followed by 200 V for 50 min). Proteins were transferred to PVDF membranes at 100 V for 1.5 h. Membranes were blocked in 5% milk/TBS-T for 1 h at room temperature and incubated overnight at 4 °C with rabbit anti-PLN (1:1,000) or rabbit anti-SERCA2a (Badrilla A010-20, 1:1,000). After washing, membranes were incubated with IRDye 680 anti-rabbit secondary antibody (1:10,000) for 1 h at room temperature. Signals were detected using the LI-COR Image Studio system.

### Mass Spectrometry Measurement of Co-IP Samples

Briefly, approximately 5 µg of sample were loaded onto an SDS-PAGE minigel (Nu-PAGE 4-12%, Invitrogen). The proteins were purified by running them a 1.5 cm distance and stained with colloidal Coomassie blue (Supplemental Fig. S6). Next, each lane was excised in one piece and reduced, alkylated, and digested with trypsin as previously described^53^ and dried in a SpeedVac. The dried and extracted peptides were resolubilized with Mass Spectrometry buffer containing 1% iRTx peptides (Biognosys) to the final concentration of 100 ng/uL. Protein digests were analyzed on a Vanquish Neo nanoflow LC system coupled to an Orbitrap Exploris 480 mass spectrometer (Thermo Fisher Scientific) equipped with a nanospray ionization source. Approximately 400 ng of peptides were loaded onto a C18 trap column (300 µm × 0.5 cm) and separated on a 75 µm × 10 cm Bruker C18 analytical column maintained at 50 °C. Peptides were separated over a 12-min gradient from 3 to 35% solvent B (acetonitrile) at 300–500 nL/min, followed by a 95% B wash. Full MS scans were acquired from m/z 350–1650 at 120,000 resolution, 100% normalized AGC target, and 25 ms maximum injection time. DIA-MS/MS acquisition used 30 variable isolation windows spanning m/z 350–1650, 30,000 resolution^54^, 1000% normalized AGC target, automatic injection time, a 3-s cycle time, and HCD at 30% normalized collision energy. Three technical replicates were acquired per biological replicate.

### Data Analysis of Endogenous Phospholamban Co-IP

Co-IP MS files were analyzed using Data-Independent Acquisition by Neural Networks (DIA-NN v2.2.0, Academia)^51^. Raw DIA files were searched against a UniProtKB mouse reference proteome (version 01/22), augmented by 51 known laboratory contaminants, using an in silico predicted spectral library generated by DIA-NN. DIA-NN search parameters included a precursor m/z range of 300–1800, fragment m/z range of 200–1800, peptide length of 7–30 residues, up to 1 missed cleavage, carbamidomethylation of cysteine as fixed modification, and methionine oxidation and N-terminal acetylation as variable modifications. False discovery rate (FDR) was controlled at 1% at both precursor and protein levels. Protein-level quantification was calculated from DIA-NN precursor-level reports using the DiaAGUI R package^55^, generating LFQ intensity matrices. Technical replicates were averaged at the protein intensity level for each biological replicate prior to statistical analysis (n = 4 per condition). Protein intensities were log2-transformed and median-normalized across samples, followed by missingness classification. Differential abundance between Co-IP (PLN) and control (IgG) conditions was assessed using unpaired (Protti R package^56^) and paired (limma^57^ R package) moderated t-tests with Benjamini-Hochberg correction. The paired analysis required at least two complete biological pairs. Proteins with log2 fold change >1 and adjusted p-value < 0.05 were considered significantly enriched.

Proteins detected in all 12 Pln Co-IP measurements (four biological replicates, each measured in triplicate) and absent from all IgG measurements were classified as exclusively detected. The complete results of both statistical analyses for proteins of interest are provided in Supplementary Table S5. The Gene Ontology (GO) Cellular Component enrichment analysis was done on the 403 mapped mouse gene IDs with an FDR < 0.05, using ShinyGo v0.86 tool^58^. Subcellular localization annotations were retrieved from UniProtKB for Mus musculus and mapped by UniProt accessions. Subcellular distribution was evaluated across all retained Co-IP candidates, including significantly enriched and exclusively detected proteins.

### Confocal Imaging on NRVMs

Following seeding and treatments in 8-chamber imaging slides, NRVMs were washed with 37 °C prewarmed PBS (3×) and then fixed with prewarmed 4% paraformaldehyde for 15 min. The fixative was then washed off with PBS and cells were permeabilized with 0.1% Triton X-100 for 5 min at room temperature. Permeabilization was followed by PBS washes. Next, blocking solution was added overnight at 4 °C (1% BSA in 0.1% tween-20 PBS). After blocking, antibodies were added overnight in 150 µl of blocking solution. For colocalization, Serca2a (Cat. No. 4388S, Cell signaling) antibody dilution 1:500 and Phospholamban antibody 1:100 (Cat. No. MA3-922, Thermo Fisher Scientific) were used as positive control; Serca2a 1:500 and LdhB 1:500 (Cat. No. 66425-1-Ig, Proteintech) were used as negative control; Serca2a 1:500 and Slc25a4 (Ant1) 1:500 (Cat. No. WH0000291M1, Sigma) or Serca2a 1:500 and Vwa8 1:250 (Cat. No. 31348-1-AP, Proteintech) were used to assess colocalization. In particular, primary rabbit IgG antibodies used together were individually labelled using FlexAble 2.0 CoraLite Plus 647 (Serca2a) or 488 (Vwa8) for colocalization experiment (Proteintech, Cat. No. KFA503 and KFA501, respectively), following commercial protocol, and dissolved in blocking buffer before addition. Chambers where Serca2a:Ant1, Serca2a:Ldhb or Serca2a:Pln were co-incubated with Alexa fluor 488 goat-anti mouse IgG1 (Cat. No. A21121, Invitrogen) and 546 F(ab)2 fragment 546 goat-anti rabbit IgG H+L (Cat. No. A11071, Invitrogen) both diluted 1:1000 for 1 h at room temperature. Next, nuclei were stained with a 1:1000 dilution of Hoechst 33342 (Cat. No. H3570, Thermo Fisher Scientific). Cells were then washed with PBS. Confocal imaging was performed with a FV3000RS confocal microscope (Olympus) with a UPLSAPO 100/1.35 silicone immersion objective. Single-plane images were acquired at a resolution of 2048 x 2048 pixels (pixel size: 62 nm) with 12-bit depth. To maximize signal-to-noise ratio, images were taken with an integration count of 5. Excitation was achieved at 408 nm (emission 430-470 nm) for nuclei, at 488 (emission 500-546 nm) for Ant1, Ldhb or Pln. Serca2a was excited at 561 nm (570-620 nm) or 640 nm (650-750 nm).

### Data Analysis of Confocal Images

Image editing and colocalization analysis were performed in FIJI (ImageJ, version 1.54p) using the JaCoP plugin. The analysis was done following previously described guidelines^59^. For each condition, individual cells were cropped as regions of interest (ROIs) from the images shown in Figure 4i, and each ROI was analyzed independently. To reduce background, a median filter with a radius of 24–32 pixels was applied to generate a smoothed background image for each fluorescence channel. This background estimate was then subtracted from the original image, and a small constant offset was applied to ensure that non-signal regions approached zero intensity. The resulting background-corrected images were subsequently binarized using a low, fixed threshold to generate positive-pixel masks for each protein of the binary colocalization experiment. Colocalization was quantified using JaCoP’s object-based metrics, including positive-pixel overlap and Manders’ coefficients. The scatterplots in Figure 4i show the pixel-by-pixel relationship between the fluorescence intensities of Protein 1 (x-axis) and Protein 2 (y-axis) within a representative single-cell ROI, with each point representing the paired intensity values of the two channels at one pixel location.

### STRING Evaluation, Literature Curation, and Network Generation

Protein–protein interaction (PPI) information was retrieved using a custom script written in R available at https://github.com/hugoagno3/Simuv. Known and predicted PPIs were queried via the STRING database API (JSON network endpoint; https://string-db.org/api/json/network). All STRING queries were performed on *Mus musculus* (taxonomic ID: 10090) using STRING database version v12.0 with default functional network settings. STRING queries were complemented by manual literature curation on SIMUV or BIDACs hits. No manual curation was done at XL-MS level or for the randomized PPI networks. Associations supported by either STRING or published experimental evidence were classified as previously reported PPIs, whereas the remaining associations were considered potentially novel. Network visualization and analysis were performed using Cytoscape version 3.10.1^60^.

### AlphaFold-based structural substantiation of candidate PPIs

For the structural evaluation of intraprotein crosslinks, predicted protein structures were downloaded from the AlphaFold repository^61,62^. Binary protein structures were predicted using AlphaFold 3 through the Google AlphaFold Server (https://alphafoldserver.com), powered by the AlphaFold 3 model^63^. Mouse protein sequences were retrieved from UniprotKB. All structures were generated computationally without incorporating experimental crosslinking constraints. Throughout this study, candidate PPIs identified by SIMUV were subjected to AlphaFold-based structural substantiation by evaluating the predicted Cα–Cα distance between crosslinked residues. For each PPI, the detected inter-protein crosslinking sites were mapped onto all five AlphaFold models. The reported Cα–Cα distances were obtained from the model showing the best agreement with the experimental XL-MS data, defined as the lowest average distance across all detected crosslinking sites. Distance measurements were performed in Spyder IDE (version 5.5.1, Python 3.12.9) using the package PyMOL Molecular Graphics System (version 3.0 Schrödinger, LLC). For interpretation, predicted distances <36 Å were considered compatible with a direct physical interaction, whereas distances of 36–60 Å were interpreted as supporting spatial proximity between the candidate interaction partners.

### Additional Software Tools

Cartoon illustrations were created based on graphical components sourced from BioRender.com (graphical Abstract, Figures 1A, Supplementary 7A and 8A). Additional cartoon illustrations were created based on graphical components sourced from Servier Medical Art Figures 2A and supplementary Figure 7A and 8A (license https://creativecommons.org/licenses/by/4.0).

**Fig. 1.**
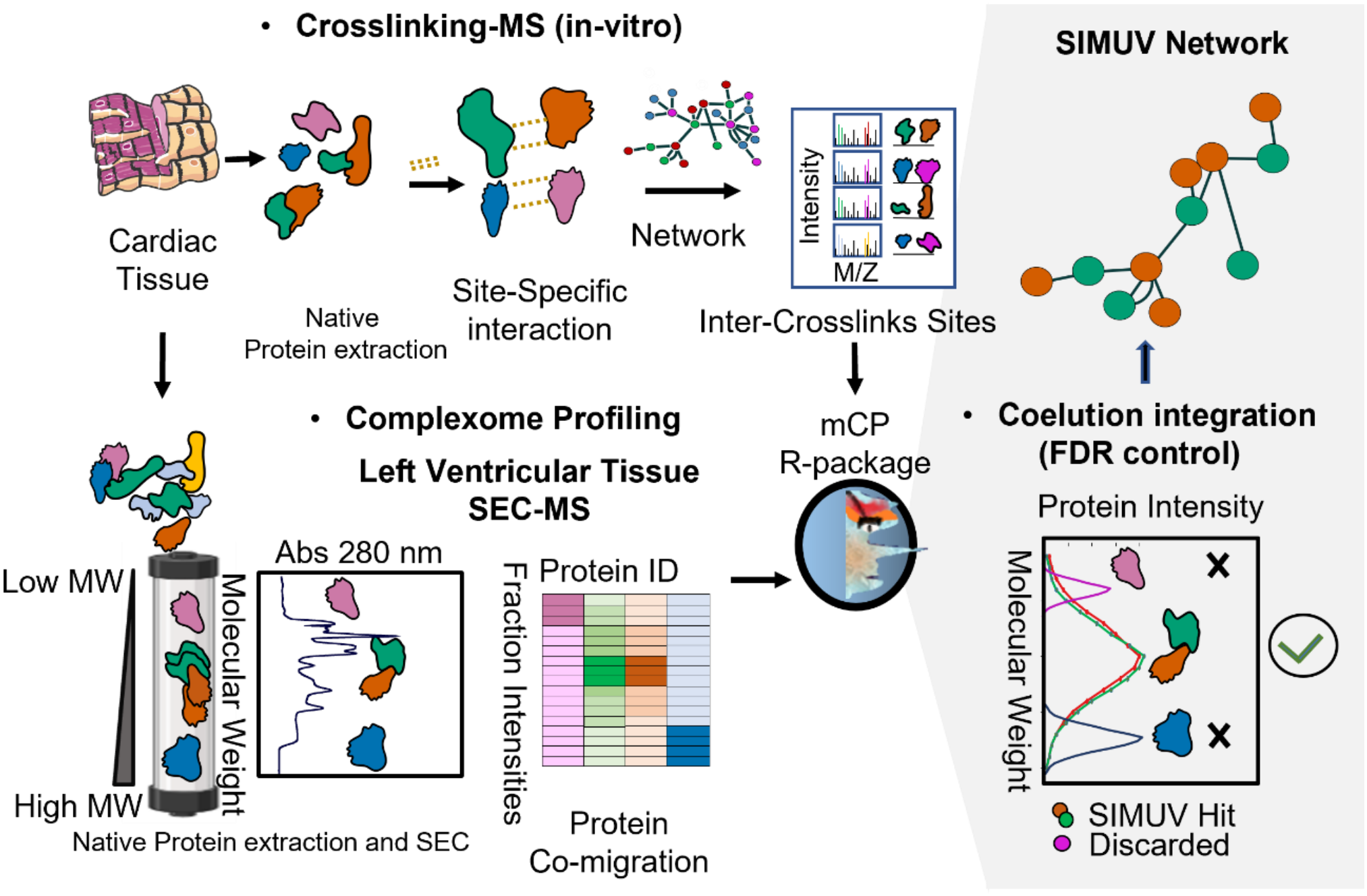
Serial Integration and Mutual Validation (SIMUV) analysis. Schematic workflow of the SIMUV approach. Cardiac tissue is crosslinked and binary interactions are reported. In parallel complexome profiling (CP) is performed in cardiac tissue. Crosslinking-derived binary interactions are queried in the CP data using the mCP R package (FDR control 5%). The resulting SIMUV hits are used to build the SIMUV network.

**Fig. 2.**
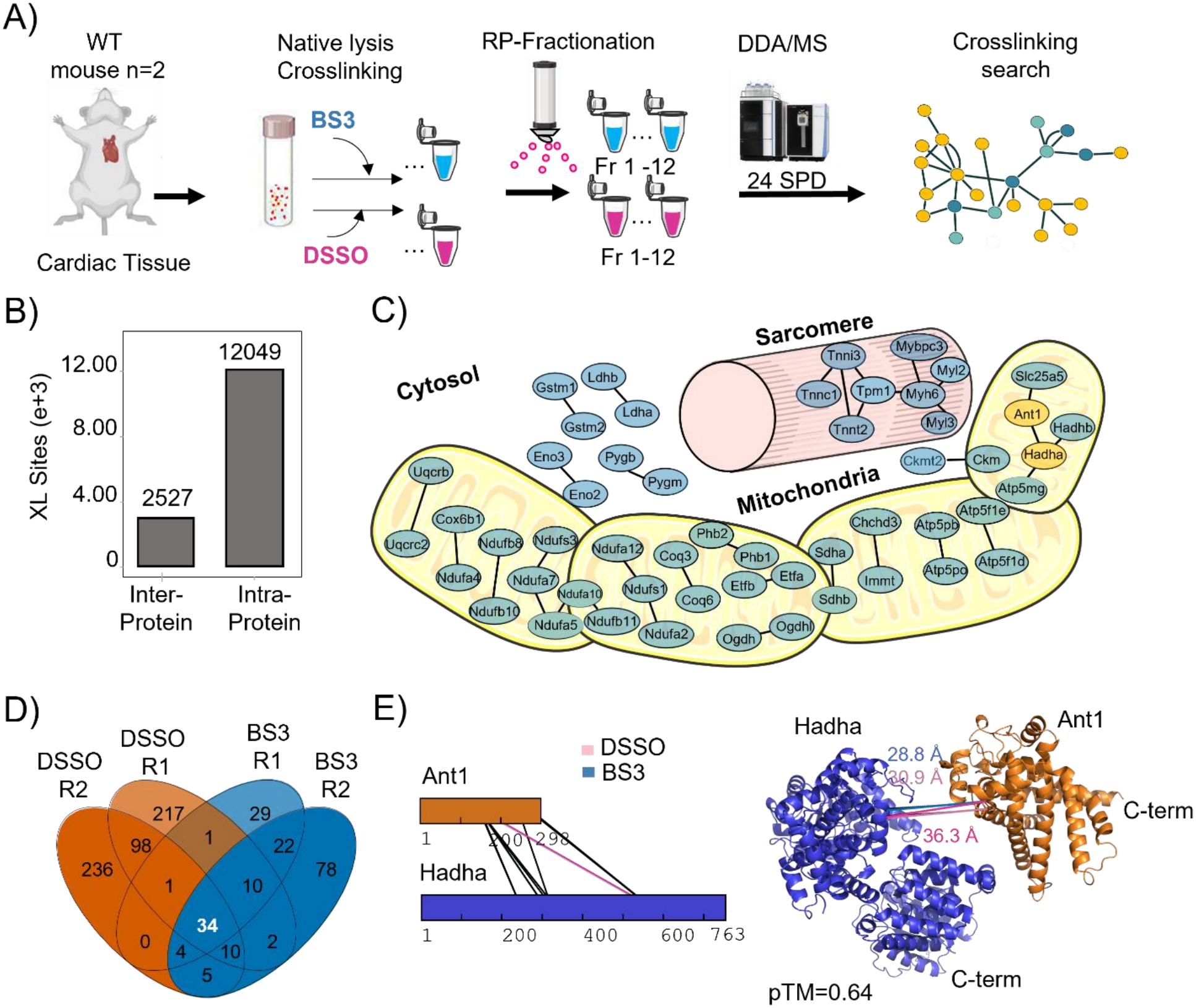
In-vitro Crosslinking-Mass Spectrometry study of Protein-Protein Interactions (PPIs) in ventricular tissue. (A) Schematic representation of the crosslinking pipeline in cardiac tissue. Mouse heart tissue is lysed under native conditions and subjected to in vitro crosslinking with either BS3 or DSSO crosslinker. The crosslinked proteins are digested, and the resulting crosslinked peptides (XL-peptides) are fractionated, and analysed by Mass Spectrometry to identify site-specific PPIs. (B) Bar graph showing the cumulative total number of identified intra- and inter-protein crosslink sites for two biological replicates (n = 2) using DSSO versus BS3. C) Network of binary interactions detected in all conditions (BIDAC). Yellow nodes indicate example selected structure for substantiation evaluation Hadha-Ant1. D) Venn diagram of binary PPIs detected by XL-MS with BIDACs highlighted in white font. E) 2D representation of detected crosslinked regions for the Ant1-Hadha binary interaction (left). Integration of the three to four shortest inter-crosslinks Cα-Cα distances detected by DSSO (pink) or BS3 (blue) onto the predicted AlphaFold structure of the binary interaction (right).

## Results

We explored the interactome of mouse cardiac myocardium using the SIMUV workflow, which is summarized schematically in **Fig. 1**. Cardiac samples were crosslinked with two protein crosslinkers DSSO and BS3, and LC-MS/MS was used to detect crosslinked peptides. In parallel, we performed CP analysis on cardiac tissue, using a SEC-CP method recently developed by our group^6^. The resulting XL-MS and CP datasets were subsequently integrated using the SIMUV bioinformatic pipeline to generate the cardiac protein interaction network.^30^

### XL-MS analysis of mouse cardiac tissue

To generate XL-MS evidence for cardiac protein interactions, we applied a fractionation-based XL-MS strategy^6,9,64^ to mouse ventricle homogenates. The same two biological replicates were independently crosslinked with either the non-cleavable BS3^65^ (n=2) or the MS-cleavable DSSO^66^ (n=2). The crosslinker reaction was performed with 2 mM crosslinker per 1 mg/ml of total protein following optimization of conditions by SDS-PAGE (supplementary Fig. S2). Crosslinked peptides were fractionated by reverse-phase chromatography and concatenated into 12 fractions measured in two technical replicates in data dependent acquisition mode (DDA). DSSO and BS3 datasets were searched using MeroX^50^ and pLink^48,49^ respectively (**Fig. 2A**). Identifications were filtered independently according to the FDR procedures implemented in each search engine before combining the resulting crosslink datasets. Across all datasets, we identified 12,049 cumulative unique intra-protein and 2,527 unique inter-protein crosslink sites (**Fig. 2B**), corresponding to 82.6% and 17.4% of total crosslinks, respectively, consistent with the expected ratios for proteome-wide XL-MS studies^67,68^.

We next focused on inter-protein crosslinks, which are relevant to study protein networks. In total, we detected 129 and 551 PPIs exclusively detected for BS3 and DSSO, respectively. Note that BS3 is a non-cleavable crosslinker; therefore, the search was done using a set of 400 proteins ranked per abundance plus Eno2 and Pln proteins. In contrast, the DSSO search was performed on the whole proteome. Among these, 34 PPIs were detected in all the biological replicates and all crosslinkers, we named these 34 interactions as BIDAC, binary interactions detected in all conditions (**Fig. 2C-D**). While 34% of the total PPIs detected by XL-MS in our study were represented in STRING^69^, all 34 BIDACs corresponded to previously reported PPIs after STRING evaluation and manual literature curation (Table 1), supporting the reliability of PPIs consistently detected across experimental conditions.

**Table 1.**
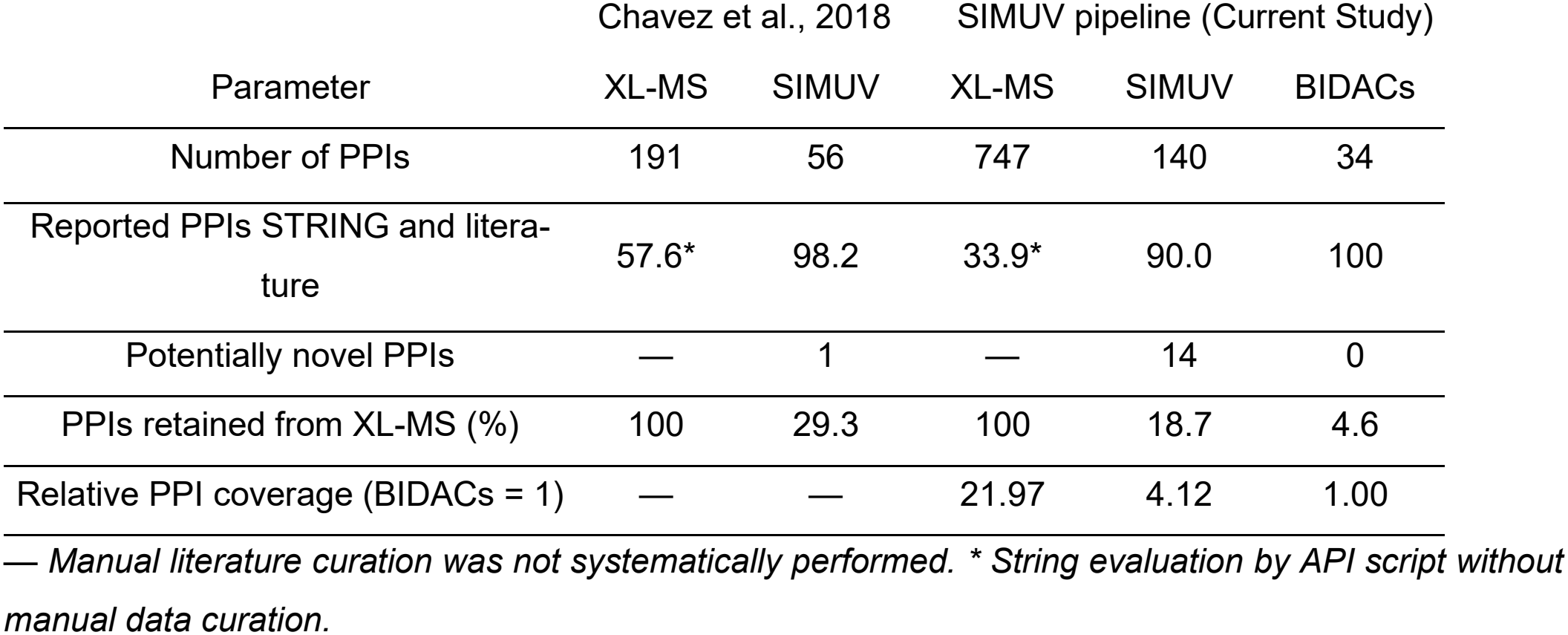
SIMUV Benchmarking. Comparison of cardiac protein interaction coverage and representation in STRING and the published literature across XL-MS and SIMUV approaches. BIDACs are PPIs detected in all biological replicates and crosslinkers in this study.

|  | Chavez et al., 2018 |  | SIMUV pipeline (Current Study) |  |  |
| Parameter | XL-MS | SIMUV | XL-MS | SIMUV | BIDACs |
|---|---|---|---|---|---|
| Number of PPIs | 191 | 56 | 747 | 140 | 34 |
| Reported PPIs STRING and litera-ture | 57.6* | 98.2 | 33.9* | 90.0 | 100 |
| Potentially novel PPIs | — | 1 | — | 14 | 0 |
| PPIs retained from XL-MS (%) | 100 | 29.3 | 100 | 18.7 | 4.6 |
| Relative PPI coverage (BIDACs = 1) | — | — | 21.97 | 4.12 | 1.00 |

— *Manual literature curation was not systematically performed. \* String evaluation by API script without manual data curation.*

To illustrate the performance of our XL-MS workflow in complex cardiac tissue samples, we further investigated two representative BIDACs: the association between Hydroxyacyl-CoA dehydrogenase trifunctional multienzyme complex subunit alpha (Hadha) and Adenine nucleotide translocator 1 (Ant1) (Fig 2E), and between Hadha and ATP synthase membrane subunit g (Atp5mg) (Supplemental Fig. S5H). We employed the AlphaFold 3 multimer predictions^63^ for structural substantiation. The predicted Cα-Cα distances for Hadha(K570)-Ant1(K272) and Hadha(K569)-Ant1(K272) were 30.9 Å and 28.9 Å for BS3 and DSSO, respectively (**Fig. 2E**). For Hadha-Atp5mg PPI, the measured Cα-Cα distances were Hadha(K570)-Atp5mg(K55) 42.6 Å and Hadha(K569)-Atp5mg(K55) 42.2 Å for DSSO and BS3, respectively (**Supplemental Fig. S5H**). These examples illustrate the reproducibility of XL-MS findings across biological replicates and crosslinking chemistries. The fact that only 34 unique PPIs were consistently detected across all experimental conditions shows a typical limitation of XL-MS, the low abundance of crosslinked peptides from inter crosslinked proteins. We therefore sought to increase the coverage of high-confidence protein interactions by integrating orthogonal evidence from CP through the SIMUV approach.

### SEC-based complexome profiling analysis of mouse cardiac tissue

For the SEC-CP arm of SIMUV, we generated one new cardiac SEC-CP dataset in the present study and used the previously published dataset of Foo et al., 2024 as an independent second replicate (n = 2). The newly generated dataset followed the same protocol as the published experiment^6^, enabling direct comparison and alignment between both SEC-CP profiles. Briefly, left ventricular tissue was homogenized under detergent-free conditions and subjected to low-speed clarification and subsequently ultracentrifuged to isolate membrane fractions. Membranes were then solubilized with C12E8, and the resulting soluble fraction was separated by SEC across an approximately 50–7000 kDa molecular-weight range. All SEC-fractions were analyzed by DIA-MS. Both CP datasets, comprising 81 fractions each, were aligned using COPAL^34^, SEC profile and molecular weight calibration are shown in Supplemental Fig. 1 and Supplemental Table 2. To verify the quality and consistency of our data, we performed a targeted protein complexes mCP search^30^, using CORUM database^52^ as target list, identified a total of 48 and 50 protein complexes for our SIMUV CP and Foo et al. CP datasets, respectively. Among these, 33 protein complexes were shared in both datasets, including the 20s proteasome, COP9 signalosome complex, Skeletal muscle sarcoglycan complex SGC, alpha−beta−gamma−delta, and respiratory chain complex I and (ER)-localized multiprotein complex, Ig heavy chains associate. Importantly, the reproducible detection of multiple established protein complexes provided a quality benchmark for the SEC-CP datasets and supported sufficient preservation of native protein assemblies under the shared tissue-processing conditions used as the experimental basis for both the SEC-CP and XL-MS arms of SIMUV.

### Integrating XL-MS and CP data with SIMUV approach

The SIMUV pipeline was designed to serially integrate XL-MS and CP datasets for the mutual validation of candidate PPIs. For XL-MS, we assembled a master list of detected binary PPIs that contains the union of all interprotein crosslink hits detected across both biological replicates and both crosslinkers (DSSO and BS3). This XL-MS master list comprised 747 PPIs and was independently evaluated against each of the two SEC-CP datasets using our mCP R-package, which controls FDR of PPI detection through Monte Carlo simulations^30^. The resulting PPIs supported by two orthogonal experimental methods in at least one dataset per method, are hereafter referred to as SIMUV hits. These PPIs were used to generate a protein network, named SIMUV network (Fig. 1).

Given the distinct sources of false positives associated with XL-MS and CP, we hypothesized that the mutual validation of PPIs detected by these two orthogonal experimental methods would increase the confidence in the resulting protein interaction network. To benchmark SIMUV against an independent cardiac XL-MS dataset, we applied the SIMUV pipeline to the published XL-MS data from Chavez et al., 2018^14^, using the same two SEC-CP datasets employed in our study (n=2). We then compared the XL-MS and SIMUV level results between the two datasets. Before SIMUV filtering (XL-MS level), our study detected 747 PPIs vs 191 PPIs reported by Chavez et al., 2018. After we applied SIMUV, the remaining candidate PPIs were 140 in this study vs 56 in Chavez et al., 2018 (**Fig. 3A**), corresponding to a reduction of approximately 81% and 71%, respectively. To provide an external reference for the detected interactions, we developed a custom R tool to systematically query into STRING database (functional association network), complemented by manual literature curation of the STRING-Absent PPIs. This enabled benchmarking of our XL-MS and SIMUV datasets and the identification of potentially novel interactions. Following SIMUV filtering, the proportion of previously reported PPIs increased from 33.9% to 90.0% in our study and from 57.6% to 98.2% in Chavez et al., respectively (**Fig. 3B and Table 1**). Notably, SIMUV hits showed a high proportion of previously reported associations, comparable to that observed among the BIDACs, while additionally identifying 14 potentially novel PPIs (**Table 1**).

**Fig. 3.**
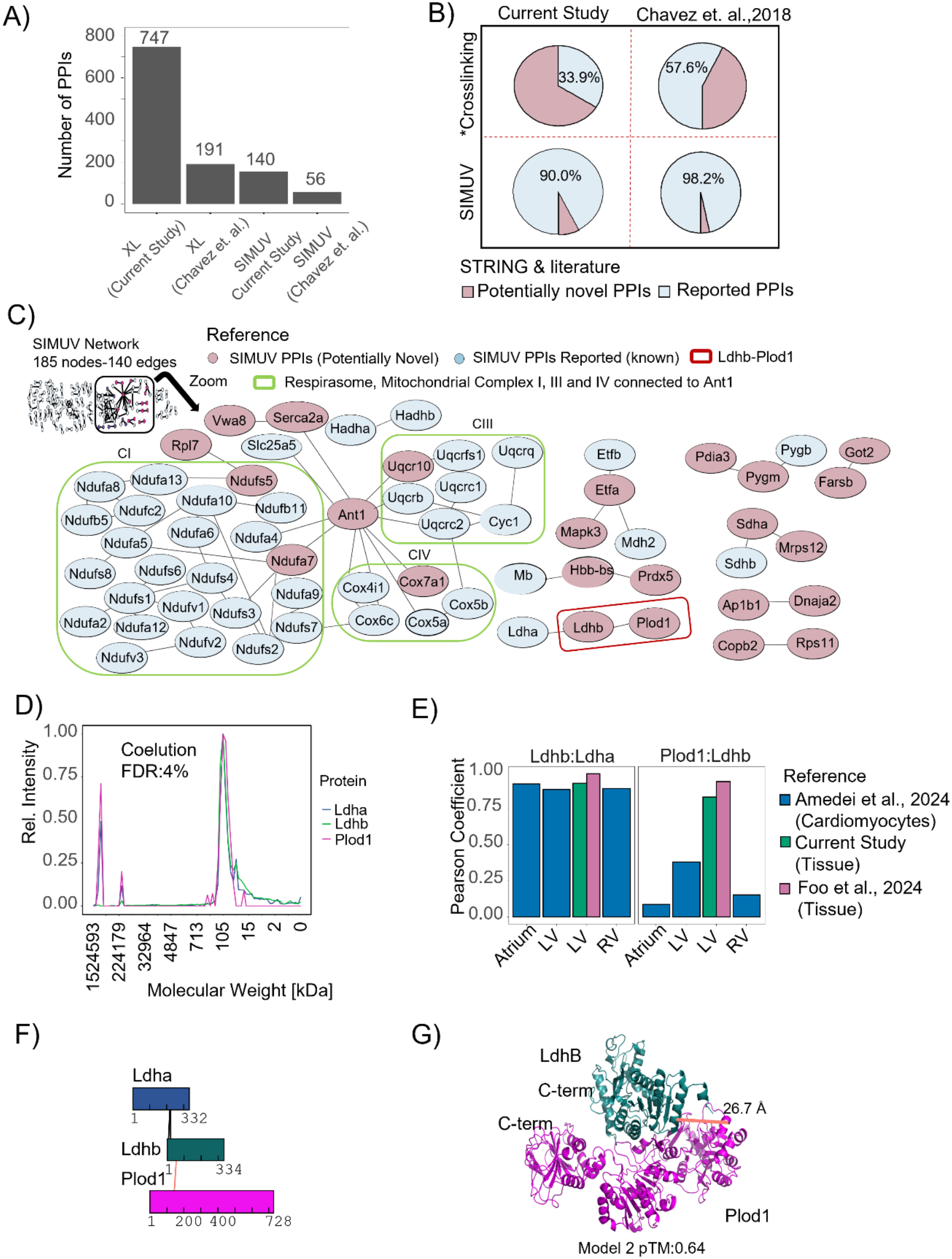
The SIMUV benchmark and representative potential novel PPIs. A) Bar plot showing total number of PPIs detected by crosslinking mass spectrometry or retained by the SIMUV approach in the current study or Chavez et al., 2018. B) Pie charts showing the percentage of previously reported PPIs based on STRING database queries only at XL-MS level (*) (upper panels) or STRING plus manual literature curation at SIMUV level (bottom panels) for the current study (left) or Chavez et. al., 2018 (right). Data were extracted from Chavez et. al., 2018 and integrated using the SIMUV approach in the current study. C) This panel displays a selection of protein network detected from the total SIMUV Network (185 nodes, 140 edges). The network highlights potentially novel (pink) and previously reported (Blue) SIMUV hits. Respirasome components (Mitochondrial Complexes I, III, and IV) associated with Ant1 are highlighted in green boxes, and the Ldhb and Plod1 association in red. D) Co-elution profiles for Ldha, Ldhb and Plod1. The plot shows the relative intensity of protein components across SEC fractions. The coelution FDR of the protein profiles was estimated using mCP R package. E) Pearson correlation coefficients of the binary coelution profiles of protein pairs for Ldha:Ldhb, Ldhb:Plod1 across different published CP datasets: isolated cardiomyocytes from Amedei et al., 2024, (Blue),and cardiac tissue from this study (green) and Foo et al., 2024 (pink). F) Simplified 2D scheme showing all inter-protein crosslinking-sites detected for the Ldha:Ldhb (linkers in black) and Ldhb:Plod1 (links in pink) interactions G) Graphical representation of the AlphaFold-predicted binary protein structure showing the experimentally detected crosslink sites and the corresponding Cα-Cα distance for the potentially novel Ldhb:Plod1 interaction.

To further evaluate the workflow, particularly the contribution of CP to the SIMUV integration strategy, we generated ten randomized PPI networks from the original XL-MS-derived interaction network and subjected them to the same CP-based filtering strategy. Compared with the 140 PPIs identified by SIMUV, randomized networks yielded an average of 42.4 ± 7.3 retained PPIs, corresponding to a 3.3-fold difference (Supplementary Fig. S8C–D). The proportion of STRING-supported PPIs averaged 16.9% across the randomized networks. Notably, the proportion of previously reported PPIs was 34% for XL-MS, 17% for CP-filtered randomized PPIs, and 90% following SIMUV integration (Supplementary Fig. S8E).

The SIMUV protein network generated by our study was constructed exclusively from experimentally derived SIMUV hits and visualised in Cytoscape. The PPIs within the SIMUV network were subsequently classified as potentially novel (pink) or previously reported (blue) based on STRING database queries complemented by manual literature curation. The resulting network consists of 185 nodes and 140 edges. The identified PPIs span different cellular compartments, including nucleus, cytosol, mitochondria and ER, reflecting the diversity of cardiac protein associations detected by SIMUV (**Supplemental Fig. S3**). In this study, we show a selected part of the network highlighting 14 potentially novel interactions (**Fig. 3C**).

### Coelution Analysis and Structural Substantiation of selected SIMUV hits

To further explore selected SIMUV hits, we investigated their protein coelution profiles and mapped the experimental inter-protein crosslinking sites onto AlphaFold-predicted binary protein structures. Ant1 showed associations with several components of the respirasome, mitochondrial complex I, III and IV (**Fig 3C**, green boxes). Associations with Ndufa4, Uqcrb and Uqcrb2 and Cox4i1 and Cox5a, were reported in a previous mouse heart mitochondria study^17^. Interestingly, our analysis shows that Ant1 is in close proximity to Ndufa7, Uqcr10, and Cox7a1 from complex I, III and IV respectively. Structural substantiation of these candidate PPIs revealed predicted Cα-Cα distances ranging from 38.1 to 50.8 Å (**Table 2 and Supplemental Fig. S5A-C**).

**Table 2.** Unique novel inter-crosslinking sites detected by Crosslinking-Mass Spectrometry (XL-MS) that were supported by Complexome Profiling (CP) using the SIMUV approach. For each novel binary interaction listed, the table specifies: the gene and UniProt IDs, the crosslinker used, the exact residue positions of the crosslink on each protein, and the Pearson correlation and its corresponding coelution FDR% from the Complexome Profiling data using the mCP R package.

| Gene 1<br>UniprotID | Gene 2<br>UniprotID | Cross-linker | Position 1 | Position 2 | Pearson coeffi-cient | FDR% | AlphaFold distance (Å) |
|---|---|---|---|---|---|---|---|
| Ant1<br>P48962 | Serca2a<br>O55143 | DSSO_R1 | 147 | 464 | 0.85 | <<5.00 | 86.6 |
| Ldhb<br>P16125 | Plod1<br>Q9R0E2 | DSSO | 60 | 142 | 0.88 | <4.00 | 26.7 |
| Ant1<br>P48962 | Serca2a<br>O55143 | DSSO R2 | 147 | 464 | 0.85 | 4.86 | 86.6 |
| Got2<br>P05202 | Farsb<br>Q9WUA2 | DSSO | 404 | 6 | 0.90 | 2.16 | 57.6 |
| Ant1<br>P48962 | Ndufa7<br>Q9Z1P6 | DSSO | 166 | 10 | 0.95 | 1.08 | 42.8 |
| Hbb-bs<br>A8DUK4 | Prdx5<br>P99029 | DSSO_R2 | 62 | 30 | 0.89 | 1.08 | 83.1 |
| Etfa<br>Q99LC5 | Mapk3<br>Q63844 | DSSO | 232 | 313 | 0.96 | 0.54 | 66.0 |
| Ant1<br>P48962 | Uqcr10<br>Q8R1I1 | BS3 | 147 | 2 | 0.97 | <<5.00 | 50.8 |
| Serca2a<br>O55143 | Vwa8<br>Q8CC88 | BS3 | 685 | 953 | 0.95 | <<5.00 | 40.4 |
| Ant1<br>P48962 | Cox7a1<br>P56392 | BS3 | 147 | 29 | 0.96 | 0.54 | 38.1 |
| Pygm<br>Q9WUB3 | Pdia3<br>P27773 | BS3 | 841 | 226 | 0.94 | 0.54 | 44.6 |

We further investigated a putative interaction between Ldhb-Plod1 (**Fig. 3C, red square, Fig. 3D-G**). In the complexome profiling dataset, we observed coelution of the proteins at approximately 105 kDa, with an associated FDR of 4% (**Fig. 3D**). We further mapped the cellular origin of these interaction profiles by comparing protein coelution patterns in complexome profiles generated from isolated primary mouse cardiomyocytes (atrium, left ventricle (LV), and right ventricle (RV) from Amedei et al., 2024) and whole cardiac tissue (LV from this study and Foo et al., 2024). A Pearson correlation coefficient >0.62, as used in previous interactomics studies^36^, was interpreted as support for a cardiomyocyte-associated interaction. While the PPI Ldha-Ldhb was mapped in both isolated cardiomyocytes and tissue, Ldhb-Plod1 showed strong correlation only in tissue, potentially originating from non-cardiomyocyte cells (**Fig. 3E and supplementary Table S3**). Notably, structural substantiation of the Ldhb(K60)-Plod1(K142) reveals a predicted Cα-Cα distance of 26.7 Å compatible with a direct physical interaction, which requires further investigation (**Fig. 3G**).

We performed a similar analysis for associations involving Etfa/Etfb, Mapk3 and Mdh2. These proteins showed coelution at 105 kDa (**Supplemental Fig. S4A**). Pearson correlation coefficients >0.62 were observed for Etfa-Etfb and Etfa-Mdh2 across all complexome profiling datasets, whereas Mapk3-Etfa showed less consistent coelution across datasets (**Supplemental Fig. S4B and Supplemental Table S2**). Notably, we detected 13 unique crosslinking sites for Etfa-Etfb, with an average Cα-Cα distance of 17.4 Å, consistent with a direct physical interaction. In contrast, the predicted Cα-Cα distances of 45.7 Å for Mdh2(K2)-Etfa(K203) supported spatial proximity, whereas the distance of 66.0 Å for Mapk3(K313)-Etfa(K232) provides limited structural support (**Supplemental Fig. S4D**). Lastly, we evaluated structural substantiation of two potentially novel PPIs, Farsb-Got2, and Pdia3-Pygm, yielding predicted Cα-Cα distances of 57.6 Å and 44.6 Å, respectively, placing both candidate PPIs within the proximity-supported category defined in our structural substantiation framework (**Table 2 and Supplemental Fig. S5E-F**).

### SIMUV Identifies a Putative Interaction Serca2a–Vwa8 at the SR-Mitochondrial Interface

In cardiomyocytes, communication between the sarcoplasmic reticulum (SR) and mitochondria is essential for coordinating cardiac contraction, Ca2+ homeostasis and mitochondrial energy production^70,71^. The molecular organization of these contact sites in cardiomyocytes remains incompletely understood^72,73^. Our SIMUV approach identified candidate proximity associations between Serca2a and the mitochondrial proteins Vwa8 and Ant1 (Fig. 3C). Given that Serca2a is located at the sarcoplasmic reticulum (SR), it has been detected in mitochondria-associated membrane (MAM) fractions^72^; however, its molecular association with mitochondrial proteins remains incompletely characterized^73^. Given this knowledge gap and the limited understanding of Vwa8 function in the heart, we further investigated these associations, with particular emphasis on Serca2a-Vwa8 (Fig. 4).

**Fig. 4.**
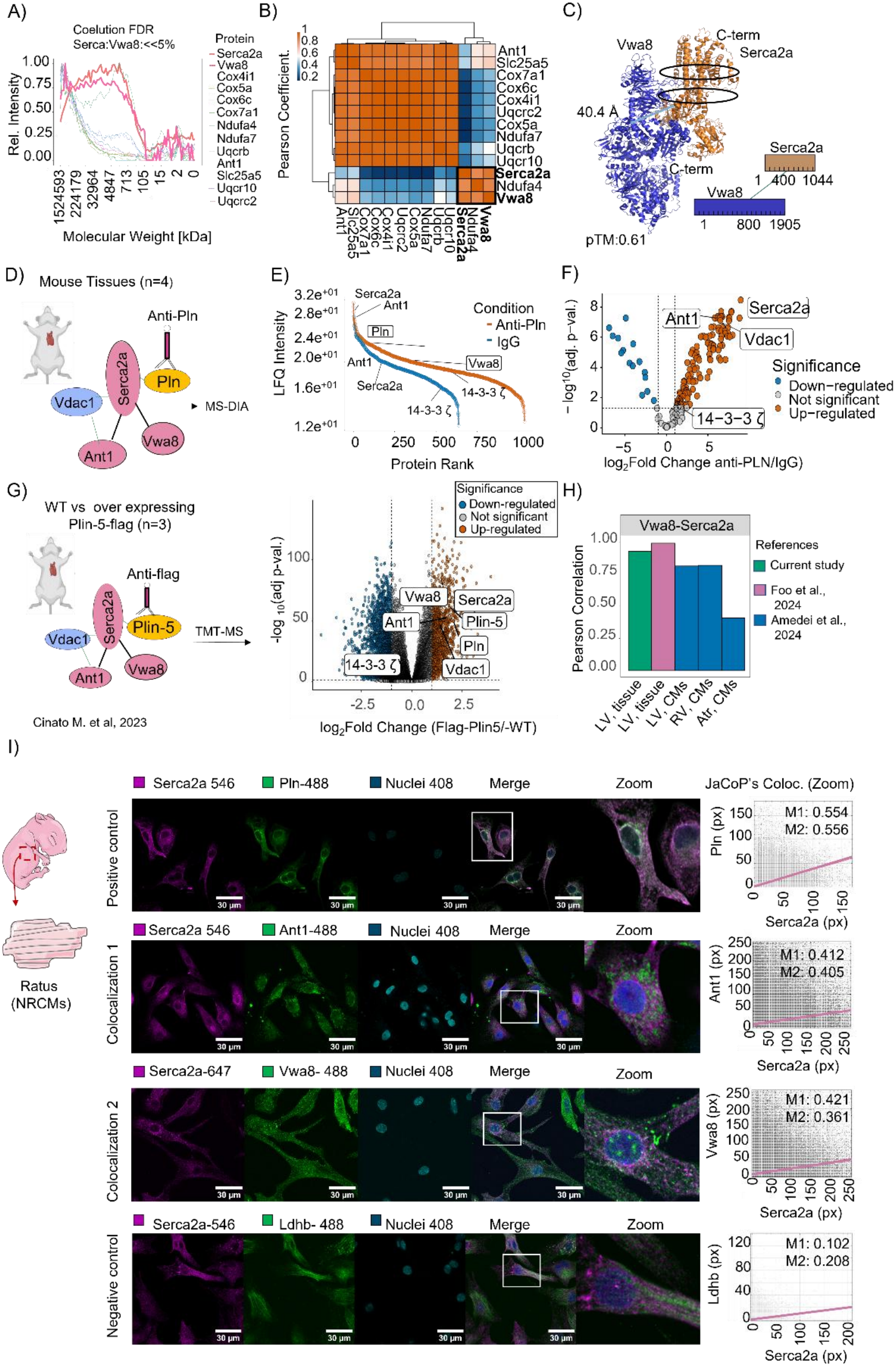
Convergent Experimental Evidence Supports a Novel Putative SERCA2a–VWA8 Interaction at the SR–Mitochondrial Interface. A–B) Co-elution profiles and corresponding heatmap showing Pearson correlations among Serca2a, Vwa8, Ant1, and representative respiratory chain proteins in cardiac tissue (SIMUV dataset). C) AlphaFold 3 model of the Serca2a–Vwa8 complex with experimentally detected inter-protein crosslinks highlighted (left) and 2D schematic of linked residues (right). Black ovals denote Serca2a membrane domains. D–F) Co-immunoprecipitation (Co-IP) of endogenous phospholamban (PLN), a known Serca2a interactor (n=4). D) schematic of pull-down targets (Serca2a, Vwa8, Ant1 and 14-3-3 ζ). Node colors: blue = previously reported PPIs, pink = potentially novel PPIs; yellow = bait protein, Pln. E) Dynamic range plot showing anti-Pln (orange) versus IgG control (blue). G) Co-IP of Serca2a from FLAG-Plin5-overexpressing mice (n=3), replotted from Cinato et al., 2023; color coding as in F. F),G) Volcano plots: proteins enriched in anti-Pln or anti-FLAG-Plin5 IPs (orange) or depleted (blue). Significance: log_2_ fold change > 1 and adjusted p < 0.05. H) Pearson correlation of Serca2a–Vwa8 co-elution profiles across independent complexome datasets (Amedei et al., 2024; this study; Foo et al., 2024) in whole heart and isolated cardiomyocytes. I) Immunofluorescence staining of neonatal rat cardiomyocytes showing co-localization of Serca2a with Pln (positive control), Serca2a-Ant1 (colocalization 1), Serca2a-Vwa8 (colocalization 2), and LDHB (negative control). Right: JaCoP’s colocalization analysis. Px: positive pixels after thresholding. Immunofluorescence image for Serca2a at 546 or 647 wavelength excitation (magenta). Protein at 488 nm Pln, Ant1, Vwa8 and LdhB at 488 nm (in green).

We investigated the coelution profiles of Serca2a, Vwa8, Ant1 and respirasome components detected in **Fig. 4A**. Notably, Serca2a-Vwa8 showed a Pearson correlation coefficient of 0.95 in cardiac tissue CP datasets (**see Table 2 and Fig. 4A**). Further clustering of these profiles grouped Serca2a and Vwa8 together with Ndufa4 (**Fig. 4 A-B**). AlphaFold-based structural evaluation revealed a predicted Cα-Cα distance of 40.4 Å for the interprotein crosslink Serca2a(K685)-Vwa8(K953), consistent with spatial proximity (Fig. 4C). In contrast, Serca2a(K464)-Ant1(K147) showed a predicted distance of 86.6 Å providing limited structural support for this association (**Supplemental Fig. S5D**). The putative Serca2a-Vwa8 interaction was absent from STRING, and to the best of our knowledge, no previous experimental study has reported this specific protein-protein association. Vwa8 and Ndufa4 were previously detected in the cardiac 14-3-3 interactome dataset reported by Qu et al. (2022)^74^, while our group demonstrated the phosphorylation-dependent association of Pln with 14-3-3 proteins in the context of mouse cardiac Serca2a regulation^75^. Given that Pln is an established regulator of Serca2a and both proteins have previously been detected in cardiac MAM fractions^72^, we selected Pln as bait to test the hypothesis that Serca2a and Vwa8 are part of a broader molecular network involving Pln and 14-3-3 proteins. We therefore established an endogenous Pln Co-IP workflow coupled to DIA-MS (n=4, Fig. 4D). We found

Serca2a, Vwa8, Ant1, Pln and Vdac1 to be preferentially or exclusively recovered in the anti-Pln Co-IP condition (**Fig. 4E-F**), with Serca2a, Ant1, Vdac1, among the top 25 proteins of the multi-t comparison unpaired analysis, and 14-3-3 ζ (Ywhaz) was not significantly enriched in the unpaired multivolcano plot (Fig. 4F, log2FC= 1.81, adjusted p = 0.098), but after paired t-test (which reduces the group variability), it turns to be enriched in Pln antibody (log2FC= 1.81 and adjusted p = 0.0082) both adjusted p-values are reported in the supplemental Table S5. We further explored the list of potential PLN interactors using a list of 403 enriched proteins by the union of significant hits in multiple-t test analysis plus hits only detected in Pln Co-IPs; cellular component enrichment analysis highlighted mitochondrial proteins involved in oxidative phosphorylation (OXPHOS), including NADH dehydrogenase, cytochrome bc1 complex, cytochrome c oxidase and ATP synthase subunits, as well as mitochondrial membrane proteins such as SLC25-family carriers, VDAC-family proteins and mitochondrial import machinery (**Table 3**). After analysis of subcellular distribution of the enriched proteins, 48.4% were of mitochondrial origin and 13.4% mapped to the SR. These findings support the co-enrichment of SR and mitochondrial proteins in endogenous Pln immunoprecipitates, consistent with their association within a broader protein proximity network. Interestingly, a previous study by Cinato M. et. al, 2023^76^ used a similar experimental strategy, and reported Plin-5 as a novel interactor of Serca2a. The authors performed Co-IP in isolated mouse cardiomyocytes overexpressing recombinant FLAG-tagged Plin-5 protein vs wild type (n=3). We analyzed the output data and found that Serca2a, Vwa8, Ant1, Pln, Vdac1 and Plin-5 were enriched while 14-3-3 ζ was down-regulated (Fig. 4G). Of note, Plin-5 was detected in our Co-IP experiment (**Fig. 4D-F**) only in one WT anti-PLN sample, probably due to its low endogenous abundance.

**Table 3.** Functional enrichment analysis of the Phospholamban Co-IP: showing the main cellular components, fold enrichment, FDR cutoff 5%, number of genes detected and genes in the pathway. For 403 genes resulting from the multiple-t-test analysis plus hits consistently quantified in WT condition.

| Pathway GO Cellular Component | Fold Enrich-ment | Enrichment FDR | nGenes | Pathway Genes |
|---|---|---|---|---|
| GO:0030964 Nadh dehydrogenase com-plex | 2.3 | 1.37E-07 | 31 | 48 |
| GO:0045271 Respiratory chain complex i | 2.3 | 1.37E-07 | 31 | 48 |
| GO:0098803 Respiratory chain complex | 2.1 | 6.46E-10 | 54 | 108 |
| GO:1990204 Oxidoreductase complex | 2.0 | 2.51E-08 | 48 | 110 |
| GO:1902495 Transmembrane transporter complex | 1.9 | 7.92E-09 | 62 | 488 |
| GO:1990351 Transporter complex | 1.8 | 4.89E-08 | 62 | 506 |
| GO:0043209 Myelin sheath | 1.6 | 0.001 | 49 | 199 |
| GO:0019867 Outer membrane | 1.6 | 0.006 | 37 | 232 |
| GO:0031968 Organelle outer membrane | 1.6 | 0.006 | 37 | 232 |
| GO:0005741 Mitochondrial outer mem-brane | 1.6 | 0.011 | 35 | 207 |
| GO:0031966 Mitochondrial membrane | 1.6 | 1.14E-15 | 166 | 803 |
| GO:0005743 Mitochondrial inner mem-brane | 1.6 | 1.67E-11 | 131 | 536 |
| GO:0005740 Mitochondrial envelope | 1.6 | 1.13E-15 | 168 | 854 |
| GO:0019866 Organelle inner membrane | 1.6 | 4.73E-11 | 132 | 587 |
| GO:0098796 Membrane protein complex | 1.5 | 4.93E-08 | 117 | 1220 |
| GO:0031967 Organelle envelope | 1.5 | 2.77E-12 | 177 | 1302 |
| GO:0005739 Mitochondrion | 1.3 | 3.46E-16 | 223 | 1883 |

We next examined the coelution of Vwa8-Serca2a across different CP datasets from isolated cardiomyocytes and cardiac tissue. We detected a Pearson correlation coefficient greater than 0.62 in LV and RV cardiomyocytes (**Fig. 4H**). Lastly, we sought to extend these findings to primary rat cardiomyocytes and assess the cross-species conservation of the identified proximity network. Cardiomyocytes isolated from neonatal rats were analyzed by confocal microscopy to study the colocalization of Serca2a-Vwa8 and Serca2a-Ant1, using Serca2a-Pln as a positive control and Serca2a-Ldhb as a negative control (**Fig. 4I**). We evaluated the degree of colocalization in single cells using Manders’ colocalization coefficients^59^. While Pln-Serca2a showed a high colocalization coefficient of approximately 0.55, Serca2a-Vwa8 and Serca2a-Ant1 showed Manders’ colocalization values in a range of 0.36-0.42 and the negative colocalization control Serca2a-Ldhb showed Manders’ values <0.2 (**Fig. 4I right panels**). Although conventional confocal microscopy cannot resolve direct protein–protein interactions, the partial colocalization of Vwa8 with Serca2a-positive SR regions supports the spatial plausibility of the candidate association identified by SIMUV.

Taken together, the consistent SERCA2a–VWA8 coelution across left and right ventricular cardiomyocytes, along with the additional proteomics and colocalization evidence, supports a novel candidate proximity association at the SR-mitochondrial interface. On the other hand, Serca2a-Ant1 represents an additional candidate association that requires further investigation.

## Discussion

In cardiovascular proteomics, intensive research efforts have aimed to elucidate the cardiac interactome^5,6,14,16–18,30,76,77^. Over recent decades, systems-wide studies have improved our knowledge of the cardiac protein networks^5^. Among the newest approaches, XL-MS^23^ and CP^32^ allowed holistic views of the interactome. A core challenge in global interactomics is balancing sensitivity and selectivity to avoid false positives, and numerous studies have strengthened the confidence of both CP^25,27,30^ and XL-MS ^40,41,48,50,78,79^ implementing FDR-controlled analysis. Building on these advances, the field is increasingly progressing from single-method workflows towards multi-method strategies in which orthogonal evidence is integrated to increase confidence in system-wide PPI detection ^21,22^.

To generate a unified and higher-confidence cardiac interaction map, we developed SIMUV, a sequential bioinformatic workflow in which candidate PPIs identified by XL-MS are subsequently queried against CP data using an FDR-controlled analysis. The underlying concept was initially explored in previous doctoral work^80^. Having previously reported a CP workflow for system-wide analysis of protein associations in cardiac samples^6,30^, the present study extends this framework in three directions. First, we established a tissue-based XL-MS workflow combining native fractionation with the complementary crosslinkers DSSO and BS3 to increase the coverage of cardiac protein interactions. Second, we developed SIMUV to serially integrate XL-MS-derived candidate PPIs with FDR-controlled CP evidence, thereby prioritizing interactions supported by both spatial proximity and protein coelution. Third, application of this strategy uncovered previously underexplored protein associations spanning mitochondrial metabolism, respiratory-chain organization, and SR calcium handling. In particular, we provide convergent evidence supporting a novel PPI between Serca2a-Vwa8 at the SR-mitochondrial interface (**Fig. 5**). Together, these findings provide a methodological and biological framework for resolving higher-confidence protein interaction networks directly in cardiac tissue.

**Figure 5.**
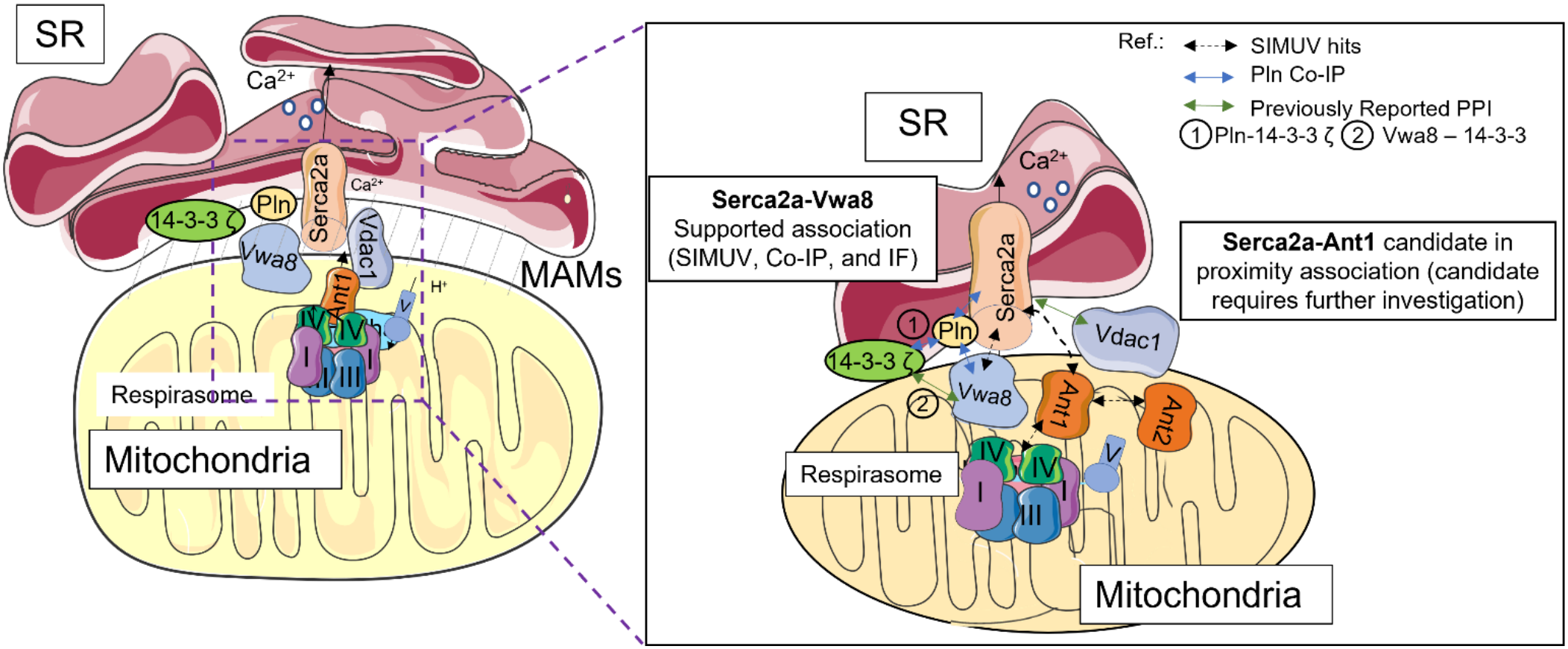
Proposed SR–mitochondrial proximity network identified in this study. (Left panel) Schematic general representation of a putative SR–mitochondrial interface involving Serca2a, Pln, 14-3-3 and the mitochondrial proteins Vwa8 and Ant1, together with respiratory-chain components. (Right panel) Magnified view highlighting SIMUV-supported protein associations (dashed black arrows), associations supported by endogenous Pln Co-IP–MS (blue arrows), and previously reported protein associations (green arrows). In particular, the Serca2a–Vwa8 proximity association is supported by convergent evidence from XL-MS, complexome profiling, co-immunoprecipitation and spatial colocalization by confocal microscopy, whereas the Serca2a–Ant1 candidate association requires further investigation. The mitochondrial network additionally includes SIMUV-supported associations of Ant1 with Ant2 and respiratory-chain components. Numbered associations indicate previously reported experimental evidence: (1) phosphorylation-dependent association of Pln with 14-3-3 proteins, including the ζ isoform (Menzel et al., 2020) and (2) association of Vwa8 with cardiac 14-3-3 family of proteins (Qu et al., 2022). The proposed model illustrates a potential SR–mitochondrial protein proximity network, whose precise molecular organization and Vwa8 membrane topology remain to be established.

### XL-MS Analysis in Cardiac Tissue

As a first methodological step, we established an in vitro XL-MS workflow for whole mouse ventricular tissue. Ventricular tissue was homogenized under detergent-free conditions and subjected to low-speed clarification before crosslinking, allowing protein assemblies released from the disrupted tissue and organelles to be interrogated while avoiding detergent-mediated solubilization. Given that the XL-MS and SEC-CP workflows shared similar sample-processing steps inspired by enriched membrane fraction protocols^81,82^, the workflow is ideal to interrogate membrane proteins as for example MAMs shown here to have great resolution. The detection of numerous protein complexes by SEC-CP provided independent support that protein–protein associations were preserved prior to XL-MS crosslinking, consistent with previous studies demonstrating preservation of native protein complexes under comparable conditions^6,9,30^. Previous XL-MS studies have demonstrated the applicability of different crosslinkers in cardiovascular research^14,16–18^. In this study, the resulting lysates were analysed in parallel using two complementary amine-reactive crosslinkers BS3 and DSSO. BS3 is a non-cleavable and membrane-impermeable crosslinker, whereas DSSO is MS-cleavable and membrane-semi-permeable, providing complementary analytical properties for capturing and identifying proximal protein residues. In our workflow, the use of the membrane-impermeable crosslinker BS3 was enabled by the in vitro experimental design, in which ventricular tissue was homogenized and clarified prior to crosslinking, increasing the accessibility of protein complexes that would otherwise be less accessible in intact tissue. At the XL-MS level, our study identified approximately fourfold as many cardiac PPIs as the seminal cardiac tissue XL-MS study by Chavez et al., 2018 (Table 1 and Fig. 3A).

### XL-MS workflow performance and reproducibility

The bioinformatics engines employed to detect the crosslinking sites also increase the orthogonality of these two crosslinkers. Although the BS3 search was restricted to 402 selected proteins, while the DSSO search covered the entire detected proteome, 34 PPIs (BIDACs) were consistently identified across both crosslinkers and biological replicates, all of which corresponded to previously reported associations (**Table 1**). Representative examples include Hadha-Ant1, previously detected by XL-MS^17^, and Hadha-Atp5mg, recently reported by proximity-assisted in vivo crosslinking (SubPiXL) study^83^. Notably, system-wide XL-MS workflow recovered both associations within a single experimental framework, without requiring prior mitochondrial isolation or organelle specific targeting. Furthermore, among our 12 unique inter-protein crosslink sites detected between Ant1-Hadha, we recovered in mouse ventricular tissue the exact inter-protein crosslink Ant1(K147)-Hadha(K569) reported by Liu et al., 2018^17^, in isolated mouse cardiac mitochondria. Our detection using a different crosslinker (BS3), further supports effectiveness of our native sample preparation and XL-MS workflow, highlighting inter-laboratory reproducibility. Our findings provide additional experimental and structural support for these associations (Fig. 2E and Supplemental Fig. S5H).

### The SIMUV Bioinformatics Approach and Benchmarking

The integration of XL-MS and highly coeluted CP profiles is an emerging frontier in the system-wide protein interactomics field^21,22^. For example, Lenz et al., 2021, used XL-MS and CP to support YacL and RNA polymerase interaction in *E. coli*^40^. O’Reilly et al., 2023^21^, used a joint analysis of binary interactions detected by CP and XL-MS in *Bacillus subtilis* for further corroboration by AlphaFold to produce high confidence binary interactions. Mostafavi et al., 2026, used XL-MS and CP as a part of their analysis to detect protein complexes in Plasmodium falciparum^22^.

We have developed a bioinformatic pipeline, SIMUV, that is focused on the system-wide serial integration of XL-MS into CP rather than a single observation of a subset of interactions. Specifically, the 747 detected binary interactions from XL-MS were evaluated in the CP matrix by our in-house-developed mCP R package, which employs Monte Carlo sampling for FDR-controlled co-elution analysis^30^. A distinctive feature of the SIMUV pipeline is that hits from XL-MS are re-subjected to FDR analysis in CP, rather than using CP only as qualitative and contextual evidence to prioritize candidates. The robustness of the SIMUV approach is reflected in the high proportion of previously reported PPIs following STRING evaluation and literature curation, 90.0% and 98.2% when we applied SIMUV to this study and Chavez et al., 2018, respectively. This increased confidence in PPI detection comes at the expense of a reduction in the total number of putative PPIs by approximately 81% and 71% relative to XL-MS alone, respectively. Importantly, compared with the BIDACs, SIMUV maintained a high proportion of previously reported PPIs (90% versus 100%) while increasing PPI coverage approximately fourfold (140 versus 34 PPIs) and enabling the identification of 14 potentially novel PPIs (Table 1). This highlights the ability of SIMUV to balance confidence, coverage and discovery potential in system-wide interactomics. However, the 12 BIDACs (35.3%) not recovered by SIMUV may partly reflect a limitation of integrating XL-MS with CP, as transient or labile protein associations captured by XL-MS may not be preserved during sample preparation and chromatographic separation. This possibility warrants further investigation (see Supplementary Fig. S8A).

To evaluate the specificity of SIMUV and the respective contributions of XL-MS and CP to its output, we investigated the impact of randomizing the XL-MS-derived protein partnerships while retaining the experimental CP data (**Supplemental Fig. S8C**). Given that CP provides an additional layer of experimental evidence, even randomized protein pairs passing the CP-based filtering may correspond to genuine protein associations not captured by XL-MS. Nevertheless, the approximately threefold lower PPI retention (42.4 ± 7.3 versus 140 PPIs) and the lower proportion of previously reported associations (mean of 16.9 % versus 90%) observed in the randomized networks support the added value of integrating two complementary experimental methods. While the proportions of STRING-supported PPIs at the XL-MS level and among CP-filtered randomized PPIs were relatively low (34% and 17%, respectively), the integration of XL-MS and CP, referred to here as SIMUV, yielded a high proportion of previously reported PPIs (90%), thereby increasing confidence in the remaining potentially novel PPIs (**Supplementary Fig. S8D–E**).

Notably, previously reported PPIs (represented by blue edges, Fig. 2C, Fig. 3C, Supplementary Fig. S3) may include associations not yet described in cardiac tissue or detected in previous studies without further biological characterization, aspects that were not systematically evaluated here. Thus, the discovery potential of SIMUV extends beyond the 14 potentially novel PPIs, for which no prior evidence was identified through STRING evaluation and literature curation.

We further evaluated nine potentially novel SIMUV hits by AlphaFold-based predicted structural modelling (**Fig. 3G**, **Fig. 4C and Supplemental Figs. S4D and S5A-G**). Among them Ant1-Uqcr10, Ant1-Cox7a1, Ant1-Ndufa7, Serca2a-Vwa8, Farsb-Got2 and Pdia3-Pygm showed predicted distances of 36-60 Å, whereas Serca2a-Ant1 and Etfa-Mapk3 showed limited structural agreement with the experimental crosslinks. Notably, the putative LdhB–Plod1 interaction showed a predicted Cα–Cα distance of 26.7 Å compatible with direct physical interaction (Fig. 3D–G). Interestingly, LdhB–Plod1 coelution was observed in cardiac tissue but not in isolated cardiomyocytes, suggesting a potential non-cardiomyocyte origin. Recent literature suggests that Plod1 accelerates TCA cycle metabolic reprogramming in hepatocellular carcinoma indirectly^84^. Thus, this interaction may warrant further investigation in pathological contexts, although its cell-type specificity remains to be experimentally established.

Lastly, the application of SIMUV to the XL-MS dataset from Chavez et al., 2018, revealed a substantial overlap with our SIMUV network (58.9% of the Chavez-derived SIMUV hits). The 23 PPIs exclusively recovered from the Chavez et al. dataset involved mitochondrial PPIs, consistent with their mitochondrial enrichment strategy, whereas the 107 PPIs exclusively identified in our SIMUV network may reflect the broader subcellular coverage of our cardiac tissue XL-MS workflow (see Supplemental Fig. S8B). After literature curation on SIMUV from Chavez et al., 2018 dataset, we identified a potentially novel interaction between Dnaja3 and Atp5f1a, which was not further investigated in this study. However, we selected a previously reported but poorly characterized association between two mitochondrial proteins Gatd3a-Aco2, for structural evaluation. The Cα-Cα distance predicted by AlphaFold for Gatd3a(K201)-Aco2(K305) was 56.5 Å, placing this candidate PPI within the proximity-supported category defined in our structural substantiation framework (**Supplementary Fig. S5G**). Although this association is detected in two previous cardiac XL-MS studies^14,17^ and in a Gatd3a:Flag Co-IP-MS experiment using isolated mouse cardiac mitochondria^85^, it was not specifically characterised in these studies. This example illustrates the applicability of SIMUV bioinformatic workflow to existing datasets and its ability to recover and provide additional support for previously underexplored cardiac protein associations.

### SIMUV Reveals a Putative Serca2a-Vwa8 Interaction at SR–Mitochondrial Interface

Recent literature has implicated Serca2a (SR resident protein) to MAMs^86,87^. Two reported functional molecular connections SR-mitochondria described so far are Serca2a-VDAC1^88,89^ and Serca2a-mitofusin-2^90^ respectively. Beyond these established markers, unbiased affinity purification mass spectrometry (AP-MS) mapping of the cardiac ryanodine receptor (RyR2) interactome by Chiang et al.^77^ showed that SR calcium-handling machinery associates with mitochondrial proteins, including Cpt1b, Aifm1, and Idh3b, highlighting the complexity of protein networks at the SR-mitochondrial interface^77^. Our SIMUV approach identified a previously unreported candidate proximity association between Serca2a and Vwa8, a poorly characterized mitochondrial protein.^90^

In our data, the overlapping CP profiles of Serca2a and Vwa8, together with their detection by XL-MS suggest their occurrence within a shared molecular environment (Fig. 4A-C). In addition, AlphaFold-based structural substantiation reveals Cα-Cα distances of Serca2a-Vwa8 40.4 Å (Fig. 4C). Consistent with these observations, endogenous Pln Co-IP from left ventricular tissue co-enriched Serca2a, Vdac1, Vwa8, Ant1 and 14-3-3 ζ (n = 4; Fig. 4D–F), providing orthogonal support for their occurrence within the same cardiac molecular environment. The additional enrichment of 14-3-3 ζ (Ywhaz) in our Pln Co-IP, together with the previously reported association of Vwa8 with cardiac 14-3-3 proteins^74^ and our previously reported phosphorylation-dependent interaction study between Pln and 14-3-3 proteins^75^, raises the possibility that Serca2a and Vwa8 participate in a dynamically regulated protein network involving Pln and 14-3-3 proteins. However, whether Vwa8 specifically associates with the ζ isoform remains to be established. Independent support for this broader network was obtained from our reanalysis of the Plin-5-Serca2a interactome reported by Cinato et al.^76^ specifically in isolated mouse cardiomyocytes. Furthermore, Vwa8 and Serca2a were both detected in Serca2a activated based SR membrane preparations from canine cardiac tissue^91^.

Despite its relatively high expression in the mammalian heart^92^, the molecular function of Vwa8 in cardiomyocytes remains poorly understood. The precise submitochondrial localization of Vwa8 is particularly relevant to the interpretation of our findings. Previous studies localized Vwa8 to the matrix-facing side of the inner mitochondrial membrane in rat liver^93^ and showed that Vwa8 deletion increased respiratory-chain complex activities in hepatocytes^94^. In cardiomyocytes, our observations of Serca2a and Vwa8 colocalization (Fig. 4I) and the identification of an interprotein crosslink between Serca2a(K685) and Vwa8(K953), with structural modelling placing the lysine 953 of Vwa8 in spatial proximity to its C-terminal region (Fig. 4C), are consistent with preliminary evidence from cardiomyocytes suggesting that Vwa8 localizes in the outer mitochondrial membrane, with its C-terminus exposed to the cytoplasm^95^. The functional implications of this spatial organization remain to be established.

Taken together, we propose a model in which Vwa8 is associated with a broader Serca2a–Pln protein network, potentially involving 14-3-3 proteins, at the SR–mitochondrial interface (Fig. 5). Given the established phosphorylation-dependent association between Pln and 14-3-3 proteins, this network may provide a molecular framework for coordinating SR calcium handling and mitochondrial function during β-adrenergic stimulation. Whether Vwa8 directly interacts with Serca2a or whether their proximity is mediated or stabilized by additional proteins, such as Pln or 14-3-3 proteins, remains to be established (Fig. 5). Furthermore, the predicted crosslinked residue distance of 40.4 Å and the potential disruption of native membrane organization during tissue homogenization warrant caution in interpreting the precise molecular architecture of this association.

Integrative systems biology approaches represent an emerging frontier in interactomics, with relatively few studies combining system-wide evidence from multiple methods to detect interactions^21,22^. Here, we developed SIMUV, a systematic approach integrating XL-MS and CP to detect high-confidence protein proximity networks in cardiac tissue. Application of SIMUV revealed previously underexplored protein associations, including a candidate Serca2a–Vwa8 association at the SR–mitochondrial interface, supported by convergent experimental evidence. This association may represent a previously unrecognized molecular connection between SR calcium handling and mitochondrial function. SIMUV not only increases confidence in previously reported protein associations but also enables the de novo identification of previously unrecognized protein associations, providing an experimental foundation for their biological investigation. The approach has potential applications to other tissues, cellular models and less-characterized organisms.

## Acknowledgments

HA would like to thank Resul Elgin (Georg August University Göttingen) for technical assistance with Pln pulldown experiments, and Kevin Prassad and Michael Schen (Johns Hopkins University) for NRVM isolation. CL would like to thank Jeanes Strebe (University Medical Center Göttingen) and Monika Raabe (Max Planck Institute for Multidisciplinary Sciences) for excellent technical assistance. Mass spectrometric analysis was supported by the UMG Core Facility Proteomics, and the Mass Spectrometry Facility of the Max Planck Institute for Multidisciplinary Sciences, Göttingen.

## Author Contributions

Conceptualization, HA and CL, HU, OD, methodology, HA, OD, LN, OL, and CL; animal documentation and organization, BF, SS; investigation, HA; Phospholamban pull-down DEC, HA; confocal image experiments, KP, SM, HA; Formal Analysis, HA; software and scripting, HA; writing and editing, HA, DBF, CL, BF, BOR, SEL; revision of the document, all authors. All authors have read and agreed to the published version of the manuscript.

## Data availability

The mass spectrometry proteomics datasets generated in this study have been deposited with the ProteomeXchange Consortium through the PRIDE^96^ partner repository. The fractionated DSSO crosslinking datasets are available under accession PXD081118, and the fractionated BS3 crosslinking datasets are available under accession PXD081203. The pre-fractionated proteomics dataset used to select and evaluate the approximately 400 most abundant proteins is available under accession PXD081463. The complexome profiling dataset generated from mouse left ventricular tissue is available under accession PXD081520, and the phospholamban Co-IP mass spectrometry dataset is available under accession PXD081068. The mCP^30^ R repository is available at https://github.com/hugoagno3/mCP. Additional R scripts developed for the SIMUV workflow, including a tool for systematically querying STRING and classifying detected protein–protein interactions as previously annotated or not previously annotated in STRING, are available at https://github.com/hugoagno3/Simuv. To facilitate data accessibility and reuse, the processed experimental proteomics datasets and input matrices employed in the SIMUV analysis are provided in Supplementary Data S1.

## Declaration of Generative AI and AI-assisted Technologies in the Writing Process

ChatGPT (OpenAI) was used to improve the language and readability of the manuscript. The authors reviewed and edited the text and assume full responsibility for its content.

