## Supplementary Fig for "SIMUV: A Mass Spectrometry Workflow to Detect *de novo* Protein Proximity Networks in Heart Tissue"


### Supplementary figures

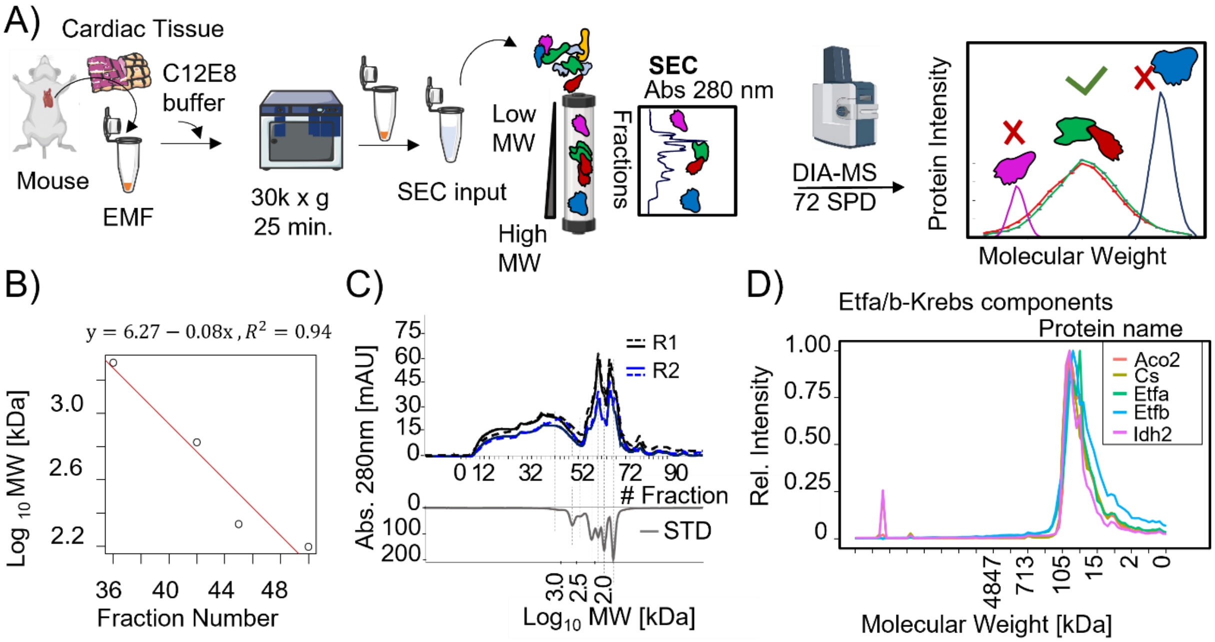


**Figure S1: left ventricular cardiac mouse tissue complexome profiling analysis by SEC-CP.** A) Schematic representation of the SEC-CP workflow. Purified membranes were solubilized with C12E8 and fractionated by SEC, and fractions were analyzed by DIA-MS. B) Linear correlation of the collected fractions vs log10 of molecular weight calibrant (MW) in the standard shown in C). C) SEC chromatogram obtained for mouse LV tissue lysates. Replicates shown reproducibility. R1 and R2 biological replicates, Dashed and strigt lines same colores are technical replicates (upper panel). Molecular weight standard (STD), in mirror (bottom panel). The vertical lines represent molecular weight peaks of the STD for calibration. D) Protein profiles vs molecular weight of Etfa/b and Krebs proteins coeluted detected in SEC-CP.

**Table S1 Molecular weight calibration on SEC-CP cardiac tissue datasets. The molecular weight vs. the fraction.**

| Molecular weight ladder (kDa) | Fig. 2 (fraction) |
| --- | --- |
| 2010 | 36 |
| 670 | 42 |
| 216 | 45 |
| 158 | 50 |

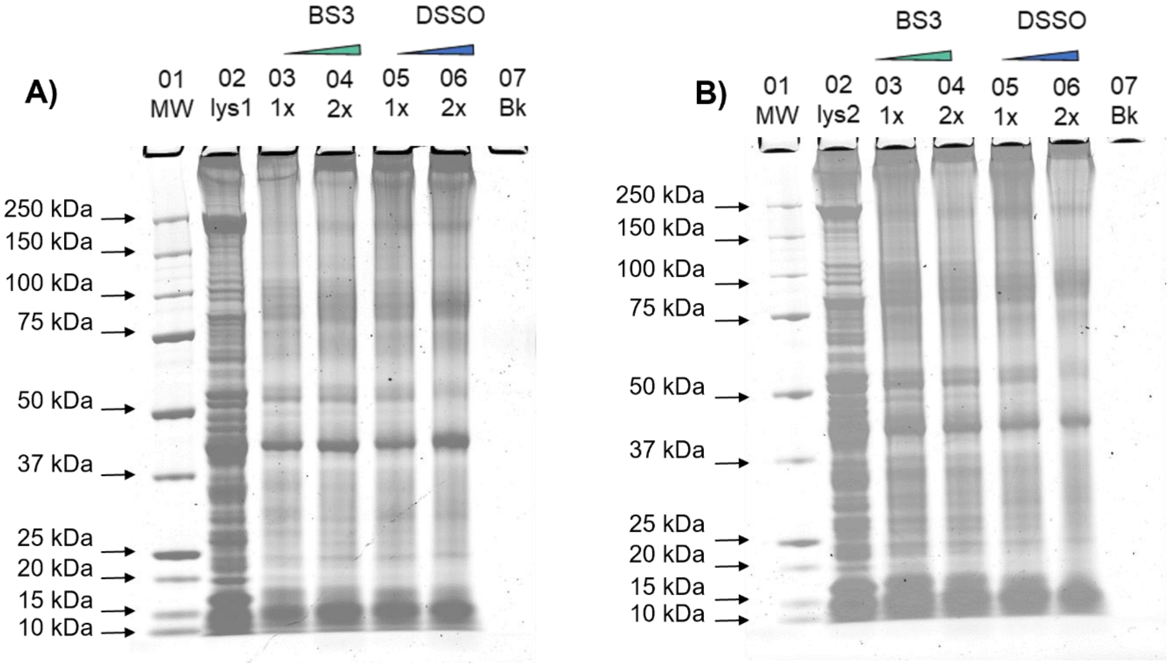


**Figure S2: SDS-PAGE analysis of mouse cardiac crosslinked lysates (n = 2).** A) Bis-tris 4-12% SDS-PAGE profiles of cardiac lysates from 28-week-old mouse replicate 1. Lanes: 1- Molecular weight marker (MW), 2- Tissue lysates (lys1), 3- lys1 crosslinked by BS3 (1x), 4- lys1 croslinked by BS3 (2x), 5- lys1 croslinked by DSSO (1x), 6- lys1 croslinked by DSSO (2x), 7- Sample buffer (Bk). B) Same as A for biological replicate 2 (lys2). Each lane contains 15 µg of protein, quantified using the BCA protein assay (Pierce kit). 1x means a molar concentration of 3.68 mM of DSSO or BS3 tested, while 2x is 7,36 mM .

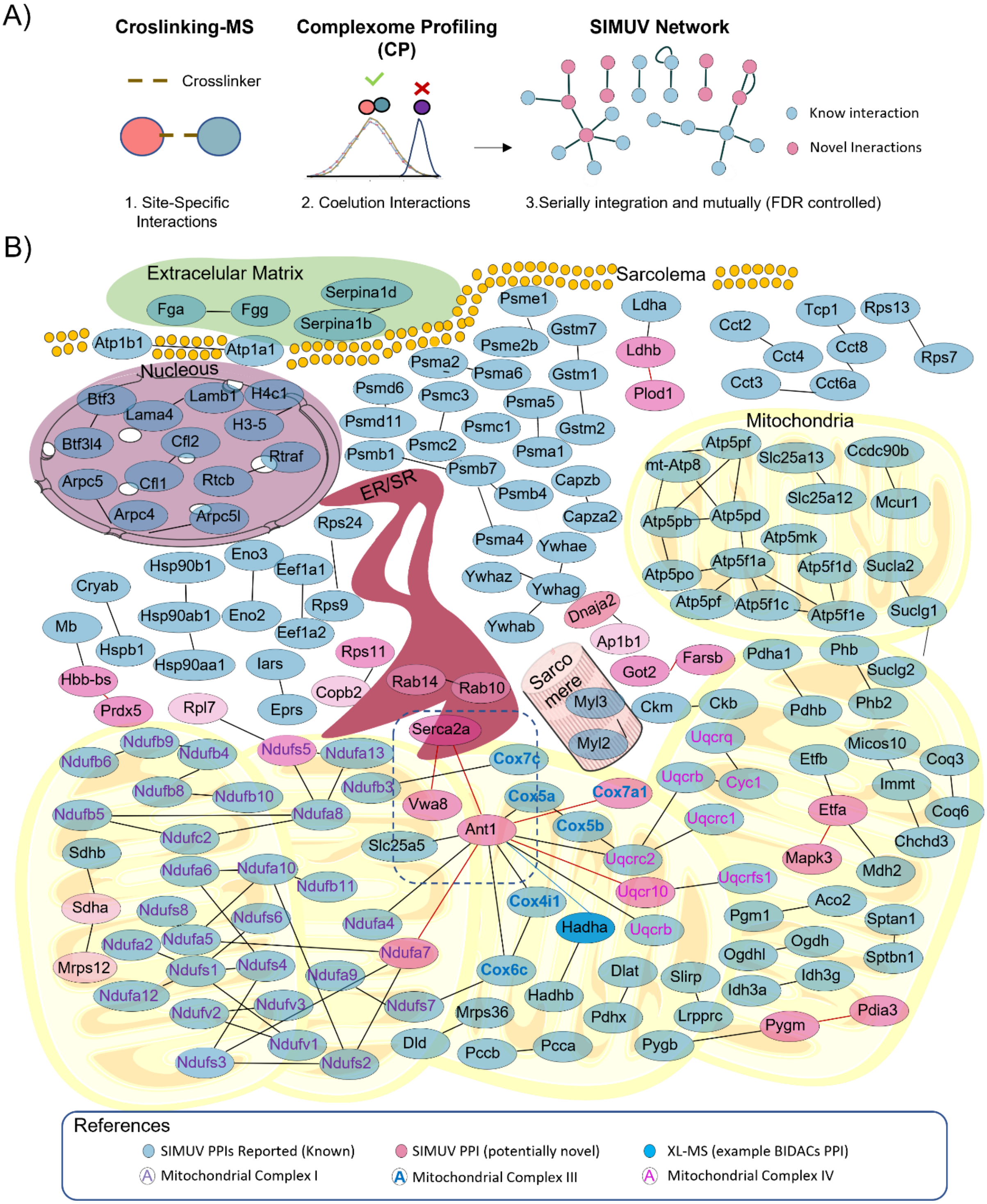


**Figure S3. Identified SIMUV Network, 185 nodes, 140 edges.** A) Summary of the strategy for the SIMUV network generation. Every binary interaction in the SIMUV network is a binary interaction detected by the crosslinking and complexome profiling experiment. B) The complete SIMUV network in a cell-type-like plot. The interactions are organized into organells according to cell-localization. The following organelles were considered: Nucleous (lila), ER/SR (red), mitochondria (yellow), Sarcomere (Salmon), Extracellular matrix (green) and sarcolemma (orange phospholipid cartoons). XL-MS BIDACs selected example (turquese node and edge), potentially novel SIMUV intraction (pink), known PPIs in string database (light blue). Gene names in violet, red, or magenta highlight Mitochondrial Complex I , III , and IV, respectively.

**Table S2. Pearson correlation evaluation corresponding to figure 3 E.** It is shown the pearson correlation detected in the complexome profiling dataset, the Pair ID as ProteinA:ProtienB, the publication origin, and the source of cardiac sample to do the complexome profiling analysis.

| Pearson Correlation | Pair | Publication | Source |
| --- | --- | --- | --- |
| 0.99 | Etfb:Etfa | Foo et al., 2024 | LV, tissue |
| 0.99 | Etfb:Etfa | Amedei et al., 2024 | RV, CMs |
| 0.99 | Etfb:Etfa | Amedei et al., 2024 | LV, CMs |
| 0.96 | Etfb:Etfa | Current Study | LV, tissue |
| 0.91 | Etfb:Etfa | Amedei et al., 2024 | Atrium, CMs |
| 0.96 | Mapk3:Etfa | Foo et al., 2024 | LV, tissue |
| 0.49 | Mapk3:Etfa | Amedei et al., 2024 | RV, CMs |
| 0.37 | Mapk3:Etfa | Amedei et al., 2024 | Atrium, CMs |
| 0.36 | Mapk3:Etfa | Amedei et al., 2024 | LV, CMs |
| 0.98 | Mdh2:Etfa | Foo et al., 2024 | LV, tissue |
| 0.96 | Mdh2:Etfa | Current Study | LV, tissue |
| 0.77 | Mdh2:Etfa | Amedei et al., 2024 | Atrium, CMs |
| 0.75 | Mdh2:Etfa | Amedei et al., 2024 | LV, CMs |
| 0.72 | Mdh2:Etfa | Amedei et al., 2024 | RV, CMs |
| 0.52 | Mapk3:Etfa | Current Study | LV, tissue |

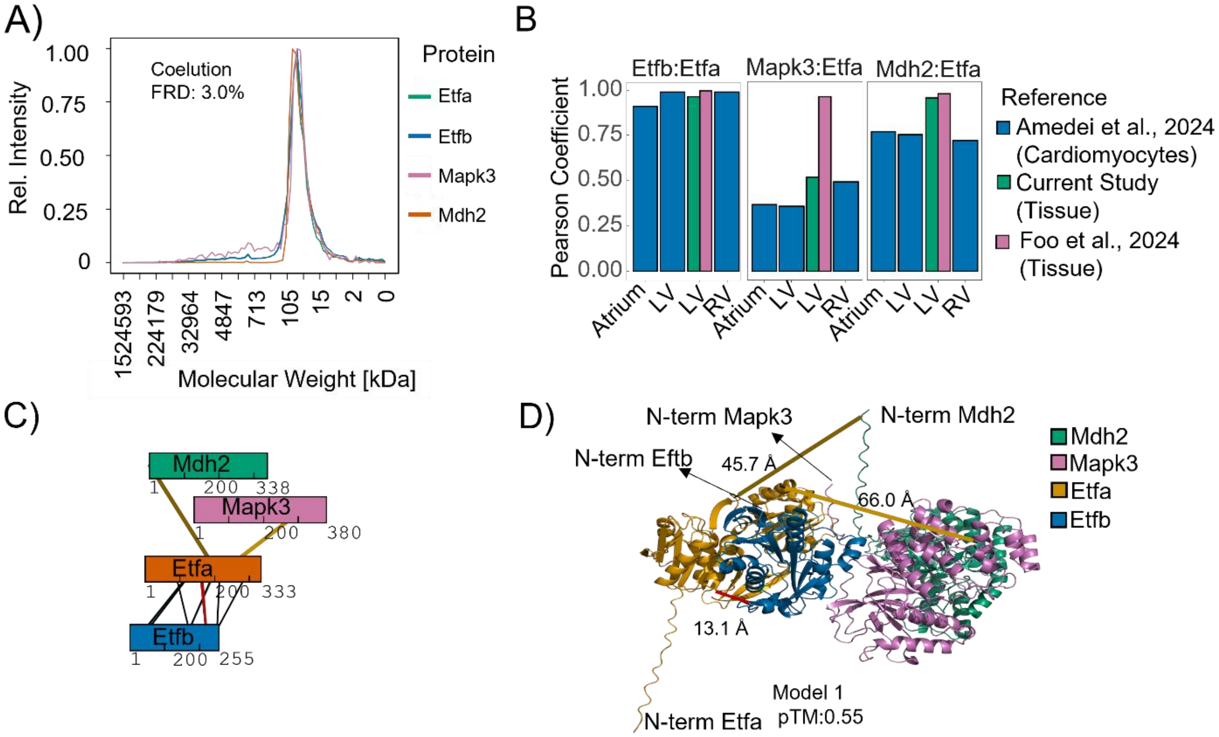


**Figure S4: Detected Etfb-Etfa-Mdh2 and Mapk3 interactions by SIMUV.** A) Co-elution profiles for Etfa:Etfb (known), Etfa:Mdh2 (known) and Etfa:Mapk3 (novel) interactions. The plot shows the relative intensity of protein components across Size-Exclusion Chromatography (SEC) fractions from Foo et. al., 2024. B) Pearson Correlation study of the binary coelution profiles of protein pairs in A) Etfa:Etfb, Mapk3:Etfa, Mdh2:Etfa, across different published datasets from Amedei et al., 2024 (isolated cardiomyocytes), this study and Foo et al., 2024 (both in cardiac tissues). C) A 2D simplified scheme showing all inter-linked sites detected in black not represented in D or a selection for structural representation in D brown, gold and orange for Mdh2:Etfa, Mapk3:Etfa and Etfa:Etfb respectively. D) Crosslinking sites represented in the predicted structural Alphafold multimer model shown in C).

**Table S3. Pearson correlation evaluation corresponding to figure S7.** It is shown the pearson correlation detected in the complexome profiling dataset, the Pair ID as ProteinA:ProtienB, the publication origin, and the source of cardiac sample to do the complexome profiling analysis.

| Pearson Correlation | Pair | Publication | Source |
| --- | --- | --- | --- |
| 0.99 | Ldhb:Ldha | Foo et al., 2024 | LV, tissue |
| 0.92 | Ldhb:Ldha | Current Study | LV, tissue |
| 0.92 | Ldhb:Ldha | Amedei et al., 2024 | Atrium, CMs |
| 0.89 | Ldhb:Ldha | Amedei et al., 2024 | RV, CMs |
| 0.88 | Ldhb:Ldha | Amedei et al., 2024 | LV, CMs |
| 0.94 | Plod1:Ldhb | Foo et al., 2024 | LV, tissue |
| 0.83 | Plod1:Ldhb | Current Study | LV, tissue |
| 0.38 | Plod1:Ldhb | Amedei et al., 2024 | LV, CMs |
| 0.15 | Plod1:Ldhb | Amedei et al., 2024 | RV, CMs |
| 0.09 | Plod1:Ldhb | Amedei et al., 2024 | Atrium, CMs |

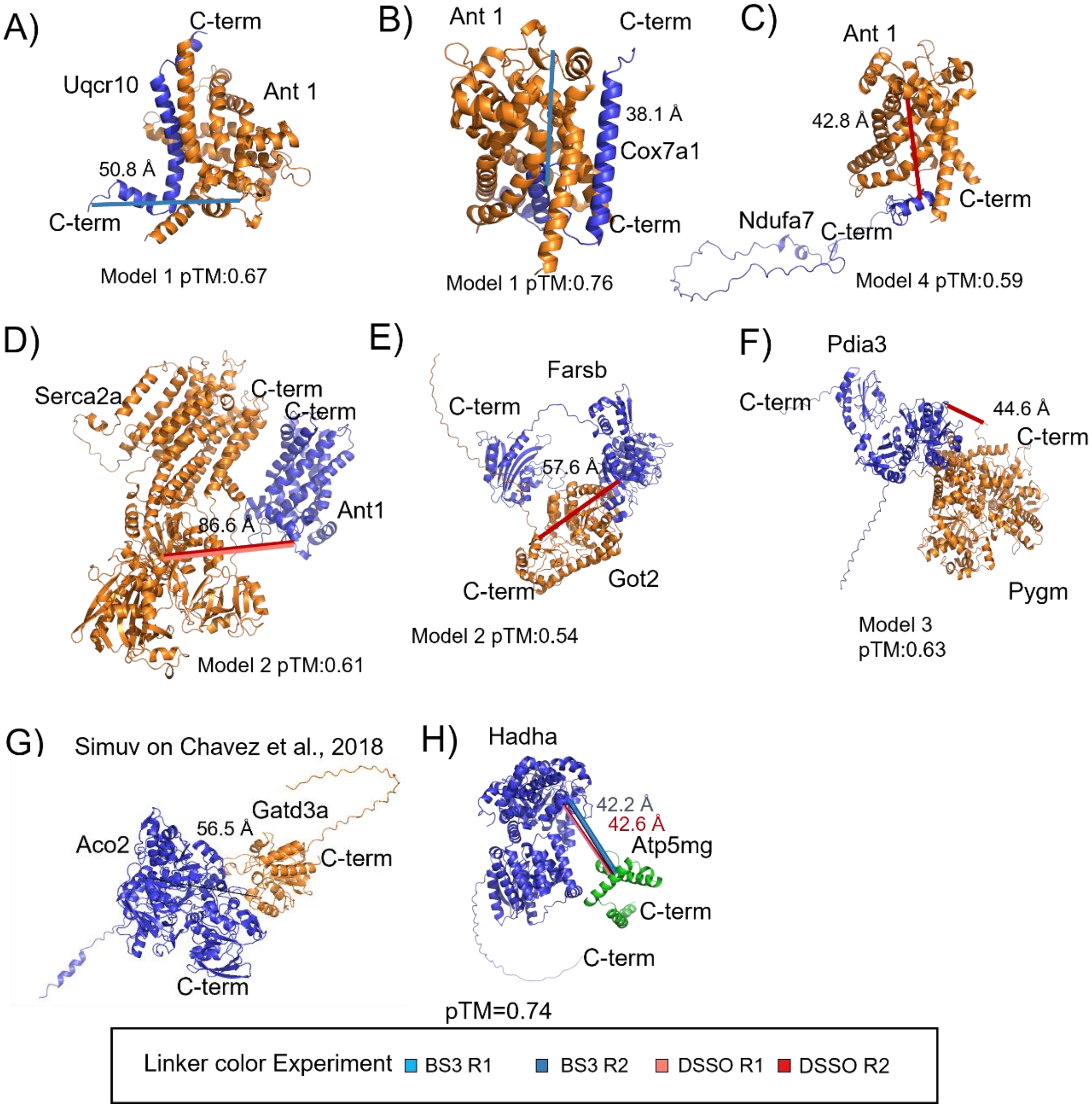


**Figure S5: Predicted binary AlphaFold Models of SIMUV novel interactions detected in this study.** A-H) Ant1:Uqcr10, Ant1:Coxa1, Ant1:Ndufa7, Ant:Serca2a, Got2:Farsb, Pdia3:Pygm, Gatd3a-Aco2 and Hadha-Atp5mg respectively. Linker color for A-G) links connector color lighblue, darkblue, light red and darkred correspond to links detected in, BS3 replicate 1 (BS3 R1), BS3 replicate 2 (BS3R2), DSSO replicate 1 (DSSOR1), DSSO replicate 2 (DSSO R2). G) Predicted structural model of binary interaction plot with distance measurement connectors detected by XL-MS of a novel interaction detected as Simuv hit between Aco2-Gatd3a in Chavez et al., 2018 XL-MS study.

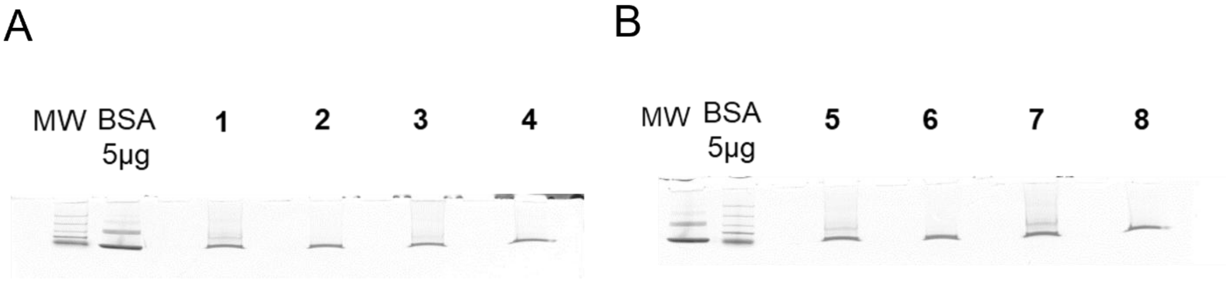


**Figure S6: SDS-PAGE short run co-inmunpreciitation of analysis of mouse cardiac enriched membrane fraction (n = 4).** A) and B) gradient 4-12% SDS-PAGE run (5 minutes run) of enriched membrane fractions from cardiac lysates 28-week-old male mouse. Samples 1,3, 5, 7 belong to 4 biological replicates (wildtype) treated with PLN antibody while 2,4, 6, 8 the IgG controls of 1,3,5 and 7 respectively.

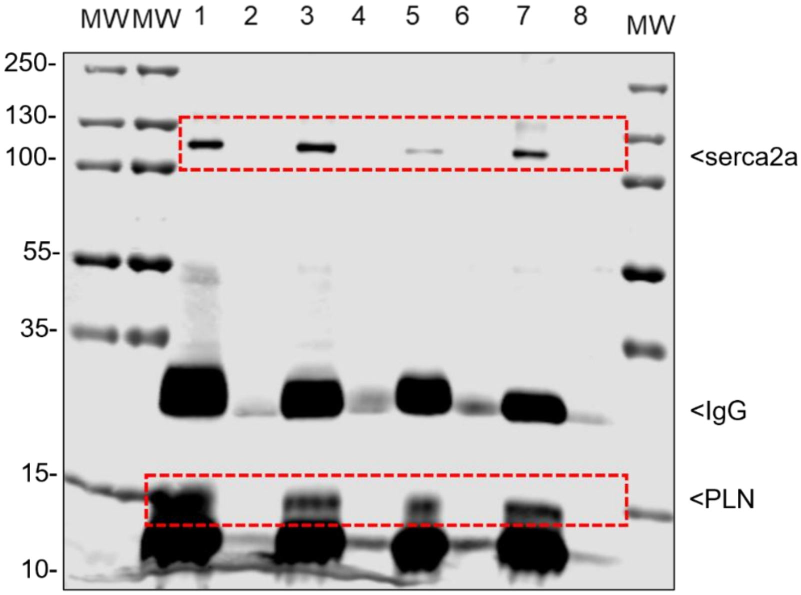


**Figure S7: Western Blot image of Phospholamban pulldowns from membrane fractions of ventricular heart tissue. Westerblot s**tainned against Phospholamban. and a wellnokwon interactor partner Serca2a. Samples 1,3, 5, 7 belong to 4 biological replicates (wildtype) treated with PLN antibody while 2,4, 6, 8 the IgG controls of 1,3,5 and 7 respectively.

**Table S4: Empirical Inter-crosslinking sites detected for Ant1 (Slc24a5) -Hadha and Ant1-Atp5mg detected by XL-MS approach and structural evaluation into predicted alphafold protein structure**. Prot. Pair: contains protein 1 and protein 2 uniport IDs, EXP: Specify the biological replicate and crosslinker where the inter crosslink was detected. Pos1 and Pos2: the position in the gen 1 or 2. The Alphafold model used and the measured distance into the predicted structure. In bold we high light the top 3 distances presents in Fig. 2E and in bold the link that was also detected by Liu Fan et. al., 2018 and our group.

| Prot. Pair | Exp | Pos1 | Pos2 | Protein1 | Protien2 | Model | Distance (Å) |
| --- | --- | --- | --- | --- | --- | --- | --- |
| P48962_Q8BMS1 | DSSO_R1 | 150 | 570 | Slc25a4 | Hadha | Model 4 | 47.95 |
| P48962_Q8BMS1 | DSSO_R1 | 147 | 334 | Slc25a4 | Hadha | Model 4 | 60.03 |
| P48962_Q8BMS1 | DSSO_R1 | 272 | 570 | Slc25a4 | Hadha | Model 4 | 30.85 |
| P48962_Q8BMS1 | DSSO_R1 | 276 | 570 | Slc25a4 | Hadha | Model 4 | 36.26 |
| P48962_Q8BMS1 | DSSO_R2 | 147 | 309 | Slc25a4 | Hadha | Model 4 | 52.13 |
| P48962_Q8BMS1 | DSSO_R2 | 150 | 309 | Slc25a4 | Hadha | Model 4 | 59.35 |
| P48962_Q8BMS1 | DSSO_R2 | 245 | 324 | Slc25a4 | Hadha | Model 4 | 69.20 |
| P48962_Q8BMS1 | DSSO_R2 | 147 | 249 | Slc25a4 | Hadha | Model 4 | 67.94 |
| P48962_Q8BMS1 | DSSO_R2 | 150 | 249 | Slc25a4 | Hadha | Model 4 | 75.61 |
| **P48962_Q8BMS1** | **BS3_R2** | **147** | **569** | **Slc25a4** | **Hadha** | **Model 4** | **38.67** |
| P48962_Q8BMS1 | BS3_R2 | 147 | 326 | Slc25a4 | Hadha | Model 4 | 59.78 |
| P48962_Q8BMS1 | BS3_R1 | 272 | 569 | Slc25a4 | Hadha | Model 4 | 28.77 |
| Q8BMS1_Q9CPQ8 | BS3_R1/R2 | 569 | 55 | Hadha | Atp5mg | Model 0 | 42.18 |
| Q8BMS1_Q9CPQ8 | DSSO_R1/R2 | 570 | 55 | Hadha | Atp5mg | Model 0 | 42.57 |

**Table S5:**. Paired and Unpaired multiple t test analysis (differential expression analysis) of selected PLN-associated proteins. Differential abundance was assessed using paired and unpaired moderated t-tests implemented in limma, with Benjamini–Hochberg correction for multiple testing.

| Protein | $Log_2FC$ | Adjusted p-value unpaired | Adjusted p-value paired |
| --- | --- | --- | --- |
| Serca2a | 8.96 | $3.88 \times 10^{-9}$ | $2.31 \times 10^{-33}$ |
| Vdac1 | 6.49 | $8.51 \times 10^{-8}$ | $3.80 \times 10^{-20}$ |
| Ant1 | 6.45 | $6.21 \times 10^{-8}$ | $5.67 \times 10^{-20}$ |
| 14-3-3ζ | 1.82 | 0.0950 | 0.00821 |
| *Vwa8 | NA | NA | NA |
| *Pln | NA | NA | NA |

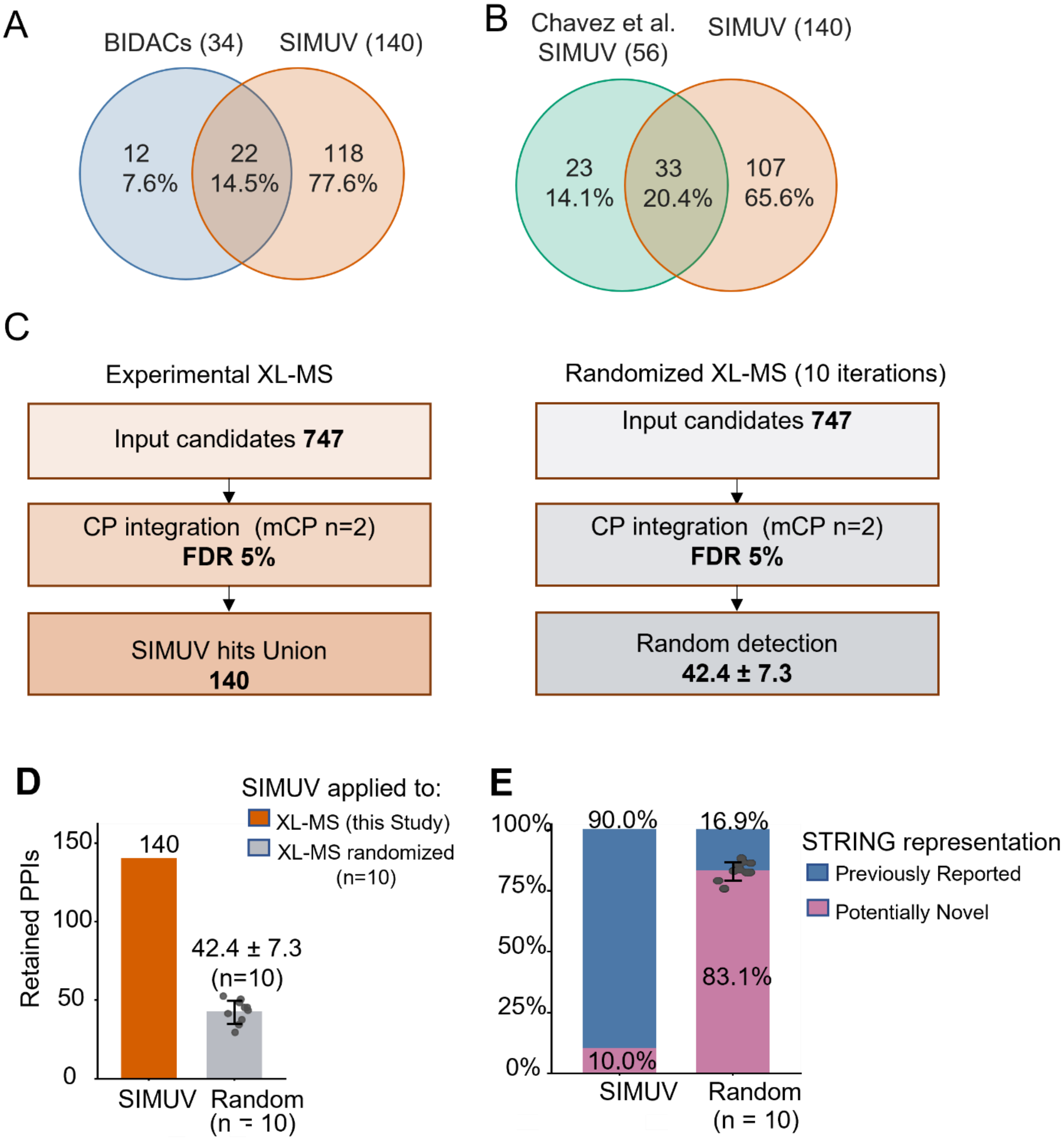


**Supplementary Figure S8. Comparative evaluation of SIMUV-derived protein–protein interactions and the contribution of complexome profiling to interaction validation. (A)** Overlap between the 34 BIDACs and the 140 SIMUV hits identified in this study. **(B)** Overlap between the SIMUV hits obtained using the independent XL-MS dataset from Chavez et al. and those identified in this study. Numbers and percentages in the Venn diagrams represent unique and shared PPIs relative to the union of the respective datasets. **(C)** Workflow for the evaluation of SIMUV selectivity using degree-preserving network randomization. Ten randomized PPI networks were generated from the original 747 XL-MS-derived PPIs, preserving protein identities and node degrees while randomizing interaction partners. The randomized networks were evaluated against both SEC-CP datasets using the same filtering parameters applied in SIMUV. Retained PPIs from both SEC-CP datasets were merged within each randomization, and PPIs overlapping with the original XL-MS-derived network were excluded. **(D)** Number of PPIs retained by SIMUV compared with the ten randomized networks. Bars represent the experimental value and the mean ± SD of the randomized networks, with individual data points representing each randomization. **(E)** Relative proportions of previously reported PPIs vs. potentially novel PPIs in the experimental SIMUV network vs. ten randomized networks.
